# The Structural Basis of Thermal Unfolding in Class II Versatile Peroxidase Reveals a Labile Heme-Adjacent Region Underlying Early Enzyme Inactivation

**DOI:** 10.64898/2026.11.30.770363

**Authors:** Khawar Sohail Siddiqui, Haluk Ertan, Anne Poljak, Jirakrit Saetang, Deepak Anand, Soottawat Benjakul, Rocky Chau, Janice R Aldrich-Wright

## Abstract

Thermal inactivation of versatile peroxidase from *Bjerkandera adusta* (VP-BA) follows pH-dependent structural trajectories in which loss of catalytic activity precedes broader unfolding, while molecular dynamics (MD) simulations reveal distinct responses in heme-adjacent regions. We combined enzyme activity measurements with far-UV circular dichroism, intrinsic tryptophan fluorescence, Soret band absorption and circular dichroism, visible absorption spectroscopy, and MD simulations under varying pH and redox conditions. Apparent transition temperatures differed among spectroscopic probes, with greatest stability around pH 4.5–5.5, indicating multiple unfolding intermediates. At pH 3.5, activity loss was followed by secondary-structure loss and increased tryptophan exposure; at pH 4.5, it was followed by heme exposure, then secondary-structure loss and heme disruption. LiP and MnP activities showed similar thermal inactivation profiles at pH 4. Visible spectroscopy revealed a thermally shifting mixture of high- and low-spin, hexacoordinate ferric heme states, while reduction of disulfide bridges with tris(2-carboxyethyl)phosphine (TCEP) decreased thermal stability and altered this balance. MD simulations identified the proximal/Mn-associated framework as particularly responsive to thermal and structural perturbations, with the greatest deviations at 350 K when proximal Ca²⁺ removal was combined with disruption of the Cys40–Cys126 disulfide. In contrast, distal Ca²⁺ removal increased His53 mobility and transiently altered its distance from heme Fe. Together, these findings connect experimentally resolved inactivation and unfolding trajectories with localized heme-adjacent structural responses and support a proposed water-mediated His53–heme interaction that may contribute to early activity loss.

## Introduction

Versatile peroxidase (EC 1.11.1.16) from *Bjerkendera adusta* (VP-BA), a white-rot fungi exhibits both lignin peroxidase (LiP, EC 1.11.1.14) and manganese peroxidase (MnP, EC 1.11.1.13) activities and belongs to Class II peroxidases. The mechanism and catalytic cycle of Class II peroxidases, involving compounds I, II, and III, as well as MnP catalysis and LiP’s long-range electron transfer (LRET) pathway, have been determined in detail. Ligninolytic peroxidases catalyse H_2_O_2_-dependent oxidative degradation of aromatic polymers, including humic substances, by generating radicals which can cleave aromatic rings, ether and C-C bonds, and by causing demethoxylation [1, 2, 3, 4, 5]. Due to these properties, the biotechnological potential of peroxidases in industries employing lignocellulosic materials has been described (6, 7, 8, 9, 10, 11].

The Peroxidase-Catalase Super-family is divided into three classes. Class I consists of yeast cytochrome c peroxidase, ascorbate peroxidase and bacterial catalase-peroxidases; Class II consists of fungal LiP, MnP and hybrid VP while Class III is represented by secretory plant peroxidases of which horseradish peroxidase, HRP, is the most studied enzyme [9, 12]. The sequence alignment and homology model of VP-BA, based on the X-ray structure of the closely related homologue VP from *Pleurotus eryngii* (PDB ID: 2BOQ), comprise the distal N-terminal and proximal C-terminal domains (Fig. 1). The heme pocket is embedded in a crevice between the two domains, and the iron is connected directly to a proximal His182. The iron in the native enzyme is in the penta-coordinated high-spin ferric state, which forms four coordinate covalent bonds with the heme and the fifth with His182. There are two structural Ca^2+^-binding sites in each domain (loosely bound distal and tightly bound proximal Ca^2+^), eight Cys residues forming four disulfide bridges, a Mn^2+^ binding site involved in MnP activity and Trp177→Leu178 involved in LiP’s LRET pathway (Fig. 1). The role of calcium has been implicated in maintaining the relative positions of proximal (H182) and distal (H53) residues which are involved in the redox-potential and acid-base activation of H_2_O_2_, respectively [3, 13]. The removal of calcium has been proposed to result in the helix movement so that distal H53 becomes the sixth ligand to the heme iron forming bis-histidine with concomitant inactivation of the enzyme [14, 15, 16, 17] or inability of VP to catalyze the oxidation of high-redox potential substrates such as veratryl alcohol [13].

**Figure 1.**
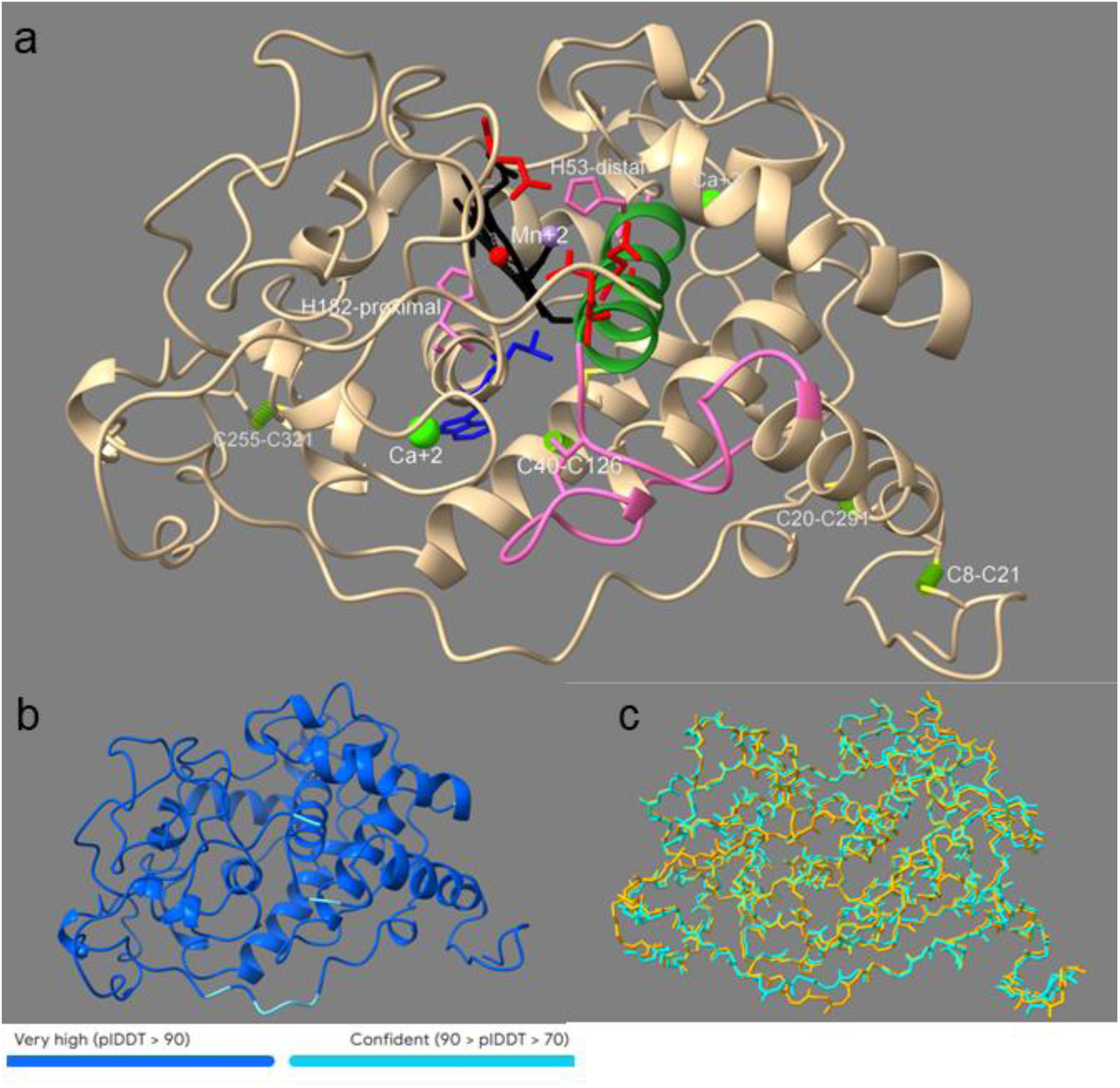
Sequence and structural analysis of VP from *Bjerkendera adusta* (VP-BA) showing 70.7% identity. **above**: Sequence alignment of VP-Ba with *Pleurotus eryngii* (VP-Pe; PDB, 2boq). Above panel, sequence; below panels, structures. Boxed resides, Domain A; unboxed, Domain B. **a**: AF3 structure of VP-BA with heme (black). The S-S bonds (green in the structure) involved in four intra-domain disulfide bridges are between C8-C21 (yellow, Domain A), C20-C291 (green, Domain A), C40-C126 (turquoise, Domain A) and C255-C321 (grey, Domain B). Acidic residues involved in MnP activity are coloured in red (E42, E46, D188), whereas Trp177, Trp257 and Leu178 residues involved in long-range electron transfer, LRET II pathway (LiP activity) are shown in blue. Distal His53 (above heme) and proximal His182 (below heme), magenta. Green, distal Ca^2+^ binding residues (in sequence) and proximal and distal Ca^2+^ are shown as spheres (in structure). Note that S-S bond between C40 and C126 locks two loops (pink) nearest to the heme region. **b**: AF3 structure colored according to pLDDT. The confidence scale is shown below the structure. **c**: Structural alignment of the AF3-predicted VP-Ba model (orange) with the VP-Pe crystal structure (cyan) yielded an RMSD of 0.898 Å across 319 aligned atom pairs. Exclusion of 10 outlier atom pairs reduced the RMSD to 0.548 Å over 309 atom pairs, indicating an exceptionally high degree of structural conservation. The AF3 model closely recapitulated the experimentally determined VP-Pe structure, demonstrating near-identical backbone architecture and conservation of the catalytic fold.

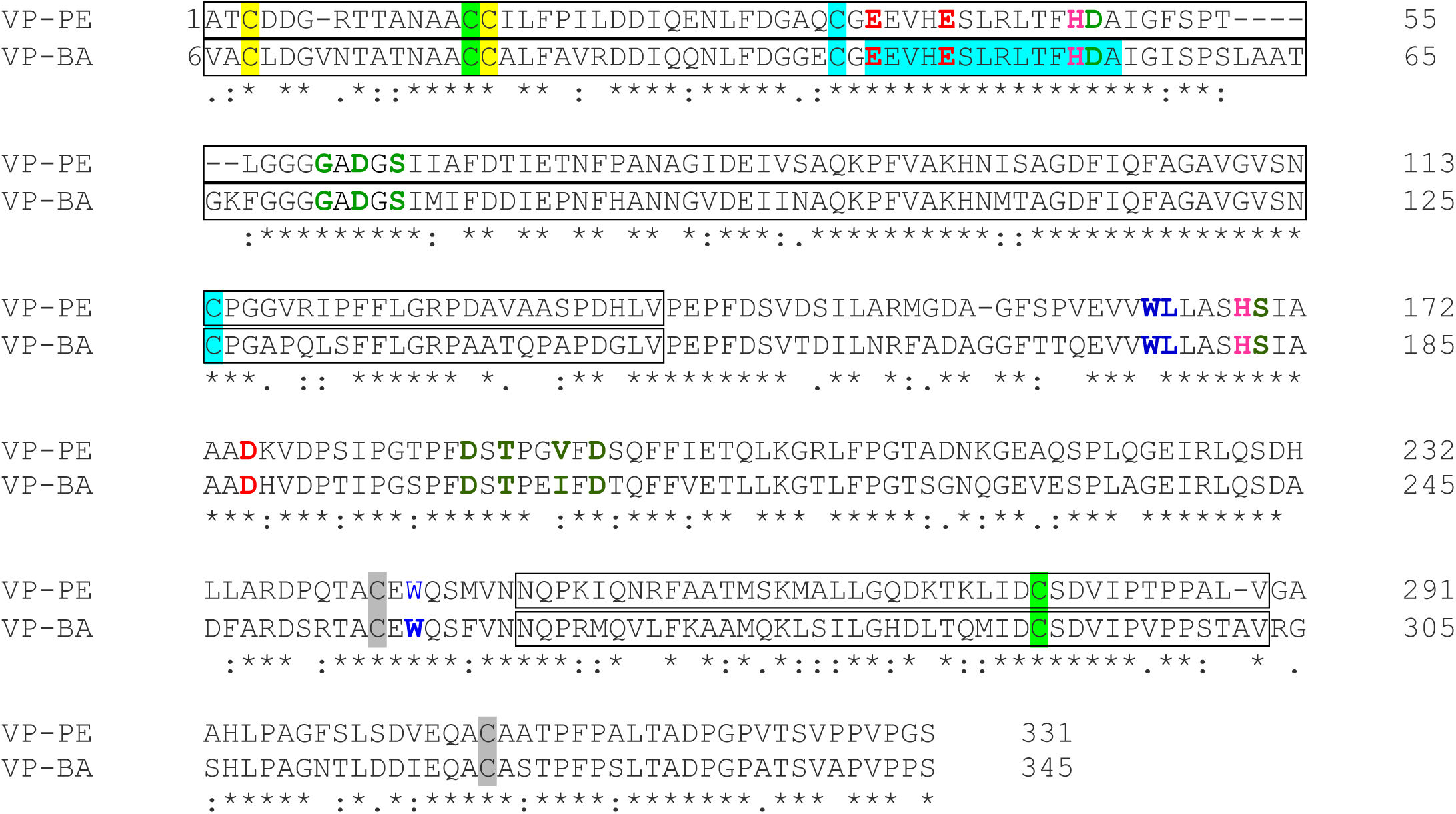

We developed calorimetric methods for studying the kinetics of both LiP and MnP activities of VP-BA using simple substrates such as dyes, veratryl alcohol, MnSO_4_ and 3-methyl-2-benzothiazolinone hydrazine/3-(dimethylamino) benzoic acid. The study revealed that VP-BA was allosterically regulated, involving uncompetitive substrate inhibition of LiP activity and homotropic activation of MnP by Mn^2+^ [5]. In a later study, we applied the calorimetric approach to extend understanding of the kinetic basis of VP-BA catalysis to complex polymeric natural substrates such as humic substances and waste-materials. The peroxidase reactions exhibited varying degrees of product inhibition or activation and exhibited sigmoidal kinetics indicative of positive cooperativity. Under conditions when both LiP and MnP were active, the kinetic data fitted to a biphasic Hill Equation, and the rate of enzymatic reaction was significantly greater than the sum of individual LiP plus MnP activities [10].

Although a lot of research has been done on the catalytic mechanism of biotechnologically important Class II peroxidases, the mechanism of unfolding in ligninolytic peroxidases has not been explored in detail. Most work on the mechanism of unfolding has been carried out on Class III Horseradish peroxidase (HRP), which can be considered as a model enzyme regarding the stability studies of peroxidases [18, 19, 20, 21, 22]. Among Class II peroxidases, most work has been performed either on MnP [23, 24] or on LiP [14, 16] at a pH (∼7.5) higher than their physiological pH (3.5 – 5.5). Furthermore, most of the work on MnP was done to determine the effect of removal of calcium [23, 24, 25] or the addition of extra disulfide bridges [17, 26] on enzymatic activity, spectral changes and inactivation kinetics rather than on the unfolding mechanism. Similar to MnP, thermal inactivation studies were carried out on LiP to determine the effect of calcium removal [14, 16]. In one study on MnP, far-UV circular dichroism (CD) and Soret band absorption spectroscopy were employed to determine global spectral changes to the secondary structure and heme environment in the presence of denaturing, reducing and chelating agents [27].

While the catalytic mechanism [28, 29, 30] and enzyme kinetics [5, 10] of versatile peroxidase (VP) have been extensively investigated, the folding, unfolding, and stability mechanisms of hybrid VP remain largely unexplored. Previous work on calcium-depleted VP-BA focused primarily on enzyme inactivation resulting from calcium removal, without addressing the underlying structural or thermodynamic basis of VP stability [13]. Likewise, a VP-PE variant obtained through directed evolution was shown to exhibit enhanced tolerance to alkaline pH, hydrogen peroxide, and elevated temperatures; however, the reported amino-acid substitutions were not mechanistically linked to VP folding or stability landscapes [31].

In a recent complementary study, we demonstrated through integrated computational and experimental analyses that Class II peroxidases, including VP and MnP, exhibit markedly reduced tryptophan-to-heme fluorescence resonance energy transfer (FRET) owing to unfavorable orientational factors, in contrast to horseradish peroxidase, where efficient FRET strongly quenches tryptophan fluorescence. Instead, VP and MnP preferentially utilize a long-range electron transfer (LRET) pathway, allowing electrons to migrate from surface-exposed tryptophan residues to the deeply buried heme center [32].

Identifying structurally labile regions within proteins is a fundamental objective in protein science, as these regions often represent the initiation sites of thermal unfolding. Mapping such vulnerable elements provides a rational basis for protein engineering strategies aimed at improving stability. For the effective industrial application of ligninolytic enzymes, a detailed understanding of their unfolding pathways is particularly important because these enzymes generally exhibit limited stability under extreme pH and temperature conditions [9, 13].

Although Class II peroxidases play important roles in carbon recycling and demonstrate considerable biotechnological potential [3, 10], relatively little attention has been devoted to understanding their thermal unfolding mechanisms. Most previous studies have focused on catalytic properties and substrate oxidation, while the structural events leading to unfolding remain poorly understood. Knowledge of the earliest destabilization events is of practical importance because stabilization of the most flexible or vulnerable regions can improve protein stability and performance under industrial conditions [33].

In the present study, we investigated the thermal unfolding mechanism of the hybrid versatile peroxidase VP-BA using an integrated spectroscopic approach. Thermal unfolding was characterized in the absence and presence of the reducing agent tris(2-carboxyethyl)phosphine (TCEP) using far-UV and Soret band circular dichroism, intrinsic tryptophan fluorescence, Soret band absorption, visible (480–720 nm) spectroscopy, and activity measurements of VP together with LiP and MnP. Experiments were performed over the physiologically relevant pH range of 3.5–5.5, where ligninolytic peroxidases exhibit optimal catalytic activity, as well as at pH 7.5 to facilitate comparisons with previous studies on ligninolytic peroxidases and horseradish peroxidase [18, 19]. To identify the putative structurally labile region associated with the onset of unfolding, molecular dynamics simulations focused on the heme-adjacent region were subsequently employed to examine local conformational flexibility and early destabilization events surrounding the heme environment at the atomic level.

## Results

### Stability of the secondary structure

Versatile peroxidase (VP) contains four disulfide bridges (Fig. 1). The raw mass spectrometric data identifying disulfide bond status following treatment with 20 mM TCEP are presented in Supplementary Table 1, while a summary of these findings is provided in Supplementary Table 2. The MS results suggest differential susceptibility of the four disulfide bridges to TCEP treatment: C40–C126 and C255–C321 showed the strongest evidence of reduction, C20–C291 was partially reduced, and C8–C21 remained intact under the conditions tested.

The unfolding of the secondary structures in VP was followed by far-UV CD at various pHs in the absence (Fig. 2a) and presence (Fig. 2b) of a reducing agent (TCEP). After thermal unfolding at 90 ⁰C and cooling to 5 ⁰C, all spectra shifted to less negative ellipticity values, indicating that the unfolding of secondary structure was irreversible (Fig. 2c, d). It is noteworthy that at pH 5.5 in the absence (Fig. 2c, green line) and at all pHs in the presence of TCEP (Fig. 2d), some residual secondary structure is still present. In addition, the second melting curve also showed that the unfolding of VP under all conditions was irreversible (data not given). The melting temperatures (T_m_) determined from the curves are given in Table 1. VP showed lowest stability at pH 3.5 (T_m_, 43 °C) and maximal stability around pH 4.5 (T_m_, 58 °C) and 5.5 (T_m_, 57 °C). At pH 7.5, where VP shows no LiP or MnP activities, the stability (T_m_, 53 °C) is intermediate between pH 3.5 and 4.5/5.5 (Table 1). The stability of secondary structures was drastically reduced in the presence of TCEP that can break disulfide-bridges (S-S) by reducing them to thiols (SH). Although the stability of VP decreased from pH 5.5 to pH 3.5, however ΔT_m_ between S-S and SH-VP was lowest at pH 3.5 (7 °C) and highest at pH 4.5 (15 °C) whereas at pH 5.5 it was 11 °C (Table 1).

**Figure 2.**
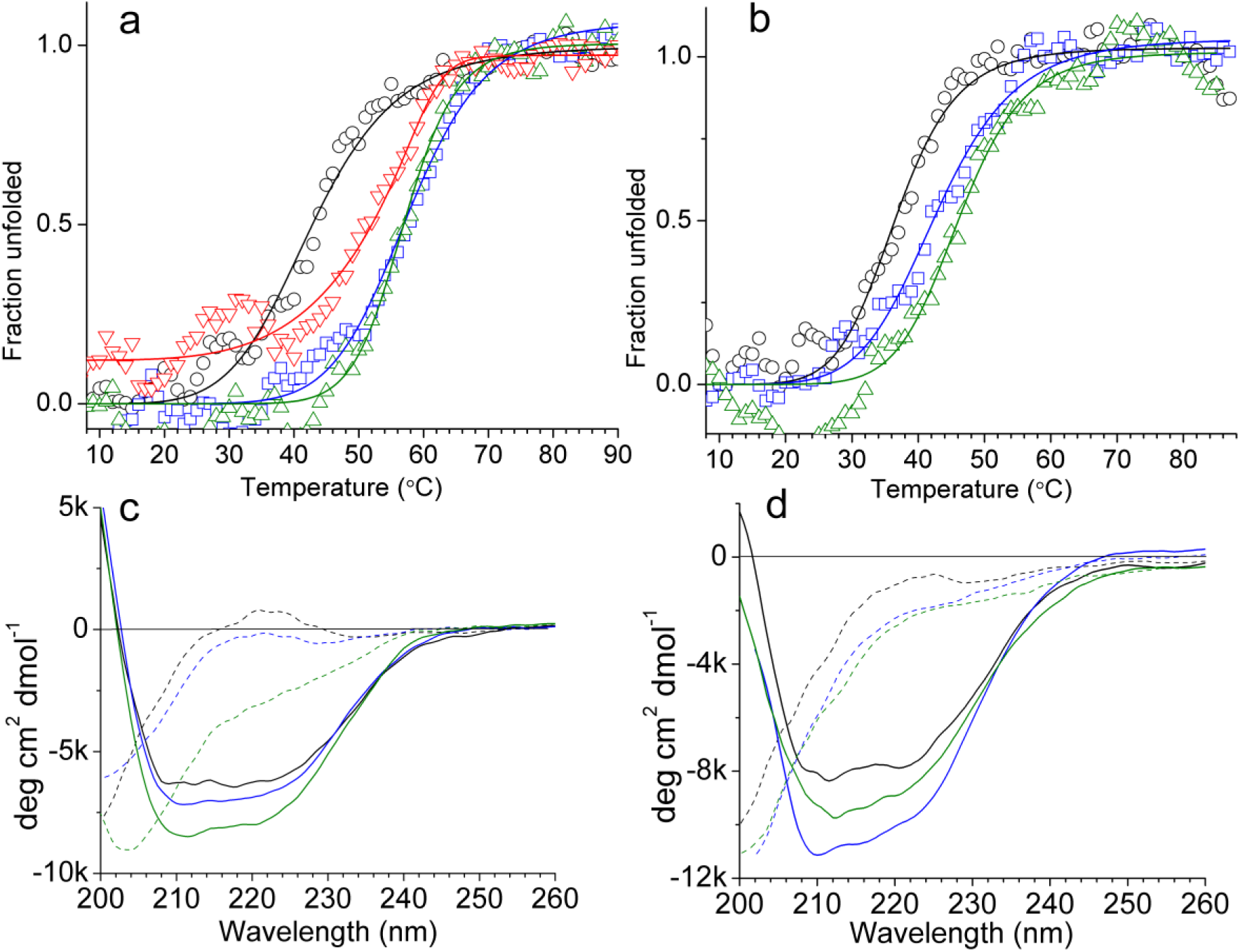
Analysis of VP by far-UV CD. Unfolding of VP monitored by far-UV CD at 222 nm in the absence (a) and presence (b) of TCEP. Black circle, pH 3.5; blue square, pH 4.5; green up triangle, pH 5.5; red down triangle, pH 7.5. c: spectrum (-TCEP); d: spectrum (+TCEP). Solid line, before unfolding; dotted line, after unfolding. Black, pH 3.5; blue, pH 4.5; green, pH 5.5. Values slightly outside the 0–1 range reflect experimental variability and normalization, and should be interpreted as approximately 0 or 1, respectively.

**Table 1.**
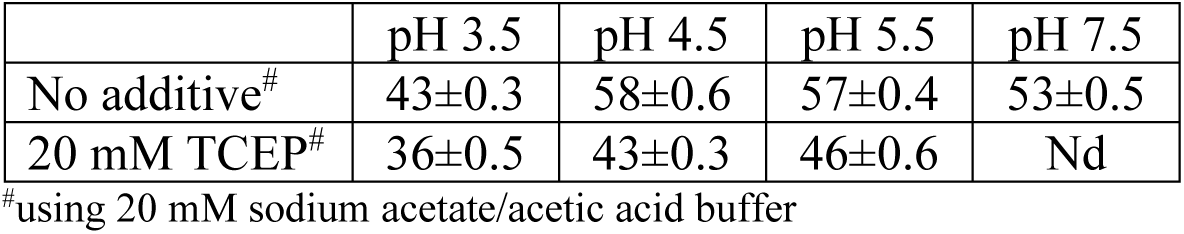
Melting temperatures (T_m_) of unfolding of secondary structure of VP determined by far-UV CD (222 nm) under various conditions.

The homology model of VP predicted five times more helical (∼ 35%) than β-structure (∼ 7%). The analysis of secondary structure of VP from its far-UV CD spectra before and after unfolding revealed that Δ_F-D_ (folded – denatured) for α-helix is positive indicating that unfolding is accompanied by a decrease in helical content. In contrast, Δ_F-D_ for both β-sheet and random coil is negative indicating that unfolding is accompanied by an increase in β-sheet content. Similar patterns were found for VP secondary structures in the presence of TCEP (Supplementary Table 3). Furthermore, Δ_F-D_ for α-helix decreased with an increase in pH, whereas Δ_F-D_ for β-sheet and random coil increased with an increase in pH (Supplementary Table 3).

In the presence of TCEP, Δ_F-D_ (No TCEP) – Δ_F-D_ (20 mM TCEP) for α-helix, β-sheet and random coil does not follow a clear pattern with an increase in pH, although significant difference in Δ_F-D_ in the absence and presence of TCEP were only found for α-helix and β-sheet at pH 3.5 and 5.5 whereas no significant difference was found for random coil (Supplementary Table 3).

### Stability of tertiary structure

The unfolding of the tertiary structure before the secondary structure implies the existence of a molten-globule (MG) intermediate state [34]. In order to examine whether the unfolding of VP is with or without intermediate forms, the protein was subjected to methods that determined tertiary structure unfolding. The unfolding of the tertiary structure of VP was followed by intrinsic Trp fluorescence (Fig. 3) and Soret band absorption spectroscopy (Fig. 4) at various pHs in the absence (Figs 3a, 4a) and presence (Figs 3b, 4b) of a reducing agent (TCEP). In the case of fluorescence, all spectra red-shifted to lower intensity values after thermal unfolding at 90 °C, followed by cooling (Figs. 3c, 3d). For absorbance spectroscopy in the Soret range, all spectra shifted to lower intensity values after thermal unfolding at 70 °C, followed by cooling (Supplementary Fig. 1ab). In both cases, the spectral analysis before and after unfolding indicates that the tertiary structure unfolding was irreversible. Furthermore, the second melting curve did not retrace the initial curve, indicating that thermal unfolding of VP was irreversible under all conditions tested. The melting temperatures (T_m_) determined from the curves for both fluorescence and Soret band are given in Table 2. Regarding fluorescence, VP showed lower stability at pH 3.5 and 7.5 and maximal stability around pH 4.5 and 5.5 both in the absence (Fig. 3a) and presence (Fig. 3b) of TCEP (Table 3). Generally, at each pH, the stability of VP was reduced in the presence of TCEP; the difference being maximum (Δ6 °C) at pH 3.5 and minimum (Δ0 °C) at 7.5. This is interesting because assuming a pK_a_ of 8.3 for the sidechain of reduced Cys residues, the thiol groups are expected to be protonated (SH) at lower pH and negatively charged (S^−^) at pH 7.5. This data on unfolding monitored by fluorescence supports the likelihood that the reduction in stability of VP in the presence of TCEP is not due to the repulsion of negatively charged sidechains per se but is due to the elimination of disulfide bridges.

**Figure 3.**
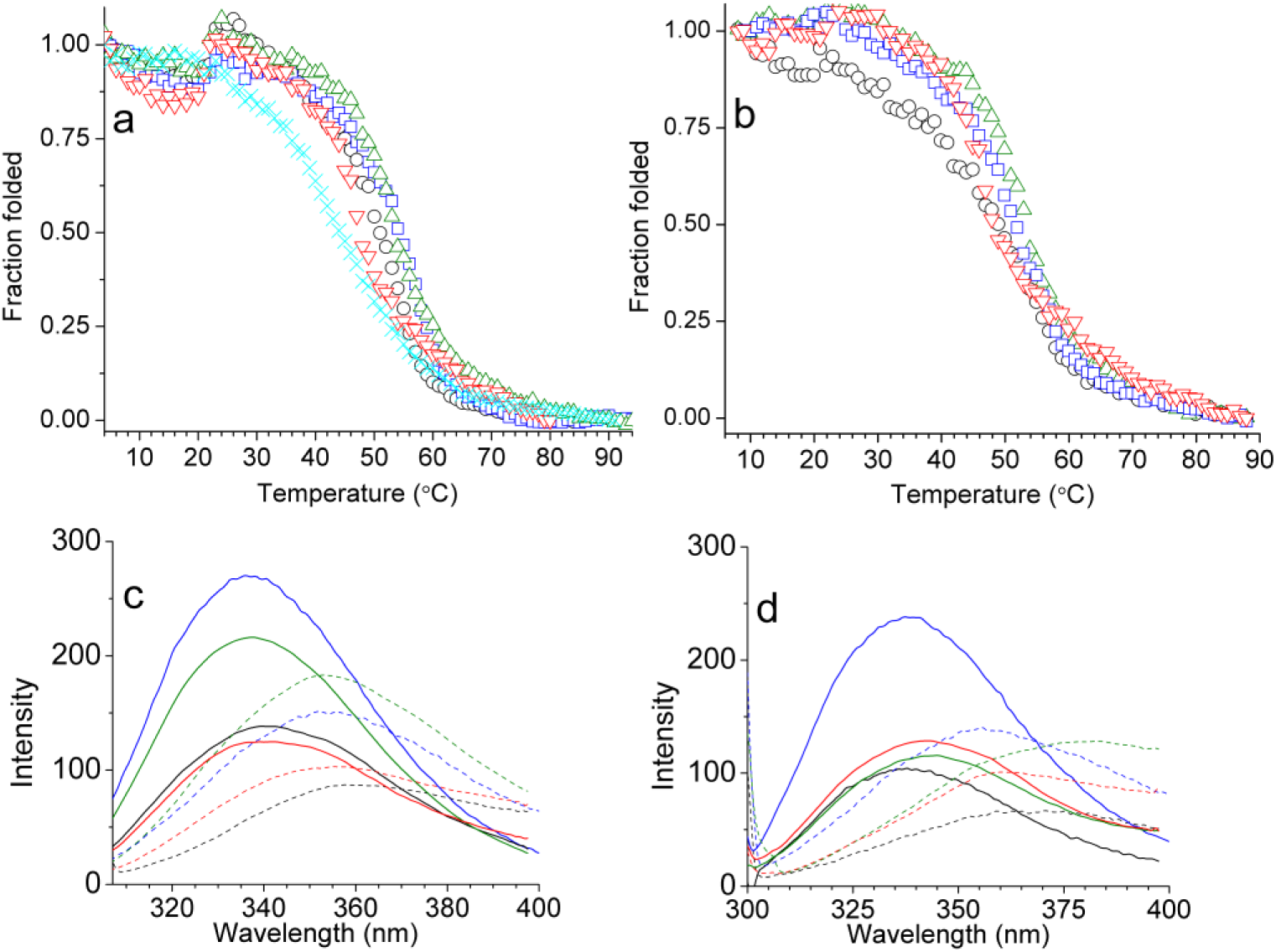
Analysis of VP by intrinsic tryptophan fluorescence. Unfolding of VP monitored by fluorescence emission at 330 nm after excitation at 295 nm in the absence (a) and presence (b) of TCEP. Cyan cross, pH 2.5; black circle, pH 3.5; blue square, pH 4.5; green up triangle, pH 5.5; red down triangle, pH 7.5. c: spectrum (-TCEP); d: spectrum (+TCEP). Solid line, before unfolding; dotted line, after unfolding. Black, pH 3.5; blue, pH 4.5; green, pH 5.5; red, pH 7.5. Values slightly outside the 0–1 range reflect experimental variability and normalization, and should be interpreted as approximately 0 or 1, respectively.

**Figure 4.**
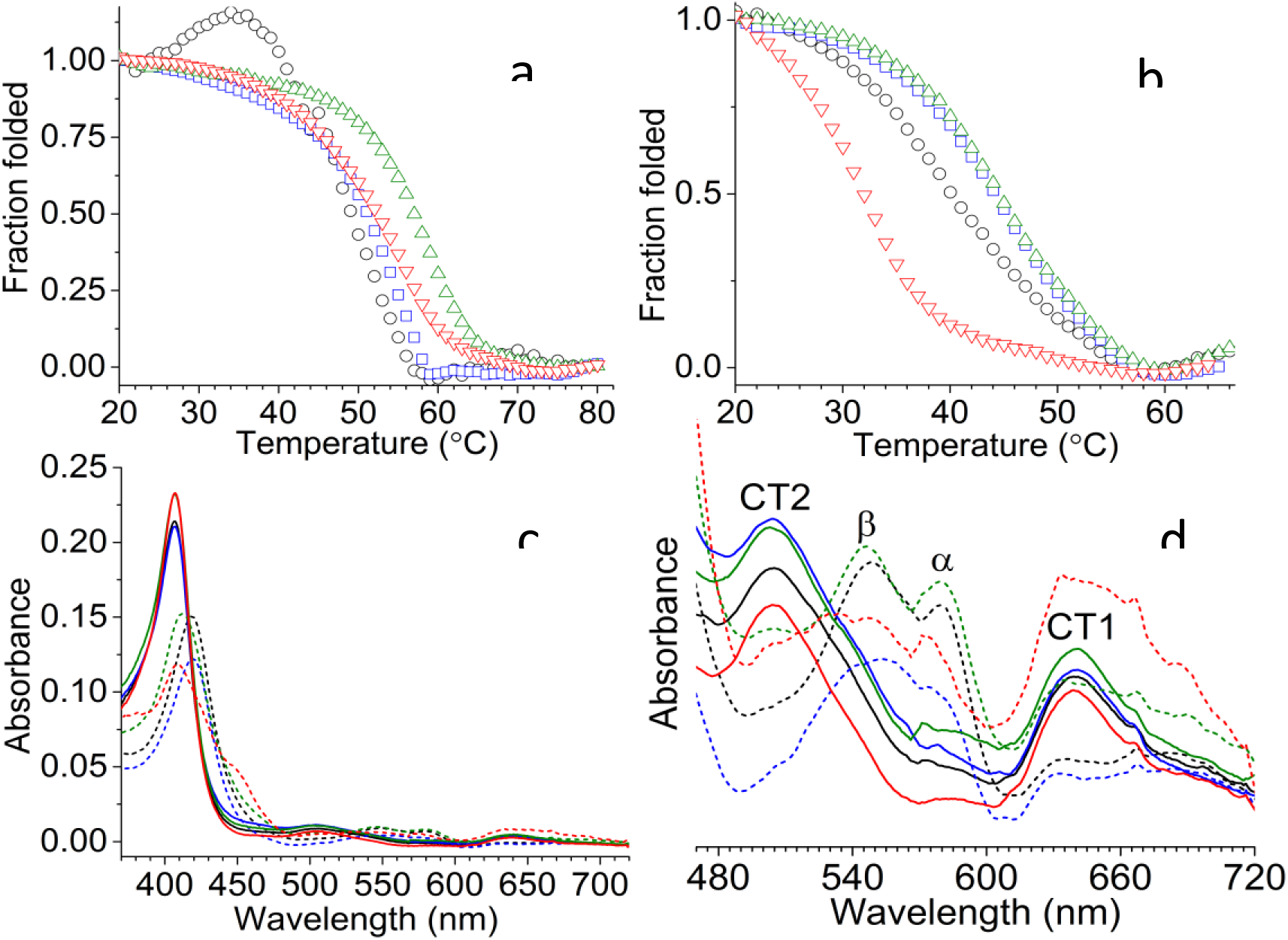
Analysis of VP by electronic absorption spectroscopy. Unfolding of VP is monitored by light absorption in the visible region (Soret band) in the absence (a) and presence (b) of TCEP. Black circle, pH 3.5; blue square, pH 4.5; green up triangle, pH 5.5; red down triangle, pH 7.5. (c): Spectra of VP at 20 °C showing Soret band. (d): Spectra of VP from 450-700 nm showing α, β and charge-transfer (CT) bands. Solid line, without TCEP; dotted line, + TCEP. Black, pH 3.5; blue, pH 4.5; green, pH 5.5; red, pH 7.5. Values slightly outside the 0–1 range reflect experimental variability and normalization, and should be interpreted as approximately 0 or 1, respectively.

**Table 2.** Melting Temperatures (T_m_) of the unfolding of tertiary structure and heme site of VP under various conditions (temperatures, pHs and with or without TCEP).

| Spectroscopy Conditions | Intrinsic fluorescence (Ex: 295 nm, Em: 336 nm) | Soret band spectrophotometry (407 nm) |
|---|---|---|
| <sup>\*</sup>**pH 3.5:**<br>No additive<br>20 mM TCEP | (<sup>o</sup>C)<br>51<br>45 | (<sup>o</sup>C)<br>48<br>40 |
| <sup>\*</sup>**pH 4.5:**<br>No additive<br>20 mM TCEP | 54<br>52 | 52<br>44 |
| <sup>\*</sup>**pH 5.5:**<br>No additive<br>20 mM TCEP | 53<br>50 | 57<br>44 |
| <sup>^</sup>**pH 7.5:**<br>No additive<br>20 mM TCEP | 48<br>48 | 52<br>32 |

<sup>\*</sup>Using 0.1 M Tartaric acid/NaOH buffer, ^0.1 M HEPES/NaOH buffer

**Table 3.** Electronic absorption maxima and probable assignments of bands for heme proteins taken from published data.

| **360-420 nm bands<br>Forms** | **Soret<br>(nm)** | **CT1<br>(nm)** | **α-band<br>(nm)** | **β-band<br>(nm)** | **CT2<br>(nm)** | **5<sup>th</sup> ligand<br>(proximal)** | **6<sup>th</sup> ligand<br>(distal)** |
|---|---|---|---|---|---|---|---|
| **4c or 5c, HS** | 370-400 | ↑640-652 | None | ↓545-546 | ↑507-519 | None or H<sub>2</sub>O | None |
| **5c, HS** | 350 and 403-408 | ↑640-652 | ↓None or ssh | ↓None or ssh | ↑495-506 | His | None |
| **6c, <sup>P</sup>HS + LS** | 408-410 | ↑600-639 | ↓None or ssh | ↓None or ssh<sup>O</sup> | ↑495-506<sup>O</sup> | His | H<sub>2</sub>O⇆OH<sup>-</sup> +H<sup>+</sup> |
| **6c, <sup>P</sup>LS + HS** | 413-416 | ↓595-645sh | ↑570-583 | ↑537-544 | ↓None, 481-504 | His | OH<sup>-</sup>, COO<sup>-</sup> |
| **6c, LS** | 411-414 | ↓None or s647sh | ↑561-576 | ↑526-541 | ↓None or s482sh | His | His |

Sh, minor peak or shoulder; None, no peak; s, small; P, predominantly; O, CT2 and β-bands may overlap; HS+LS, equilibrium mixture of HS and LS forms; 5c, 5-coordinated; 6c, 6-coordinated; HS, high spin; LS, low spin; arrows denote the decrease or increase in absorbance for that band. These band assignments are based on published data of heme proteins [14, 38, 41, 42, 71, 72, 73].

VP has two Trp residues, one of which is involved in the LRET II pathway of LiP activity and lies ∼12 **Å** away from the heme that is located between domains A and B (Fig. 1). The intrinsic Trp fluorescence can be exploited to approximate the unfolding of tertiary structure as the fluorescence intensity of the sidechain of Trp residue is reduced, with concomitant red-shifting of its emission maximum when exposed to water during thermal unfolding [35]. Soret band spectroscopy can be employed as an additional method to study the unfolding of the tertiary structure as the absorption intensity of the heme around 407 nm is reduced due to exposure of heme to water [36]. However, these two methods, based on exposure of different VP structural components to water, give different results, as shown by the measured values of T_m_ (Table 2). In the absence of TCEP, the unfolding determined by Trp exposure precedes unfolding determined by heme exposure at pHs 5.5 and 7.5. In contrast, the unfolding determined by heme exposure precedes unfolding determined by Trp exposure at pH 3.5 and 4.5 (Table 2). This shows that exposure of heme is delayed at higher pH, whereas the exposure of Trp is delayed at lower pHs, implying that different unfolding mechanisms are responsible for Trp and heme exposure at lower (3.5 and 4.5) and higher (5.5 and 7.5) pHs. Additionally, it also implies that the structure around Trp residues is destabilized more readily at higher pH, whereas heme that lies buried between two domains and is covalently linked to the proximal His residue is more readily destabilized at lower pHs.

However, in the presence of TCEP, the unfolding determined by heme exposure precedes unfolding determined by Trp exposure at all pHs with a minimum difference at pH 3.5 (Δ5 °C) and maximum at pH 7.5 (Δ16 °C). This is likely due to the presence of a critical (C40-C126) disulfide bridge that locks two loops (orange, Fig. 1b) nearest to the heme region, and removal of the bridge by TCEP is likely to destabilise the heme resulting in its earlier exposure compared to that of Trp exposure. Interestingly, one of the loops linked via the C40-C126 S-S bridge extends to the α-helix (turquoise, Fig. 1b) that includes distal His53.

It is interesting that for the intrinsic fluorescence, the difference in T_m_ between absence and presence of TCEP decreases with an increase in pH; the difference being Δ6 °C at pH 3.5 and Δ0 °C at pH 7.5 (Table 2). By contrast, for the Soret band, the difference in T_m_ between absence and presence of TCEP increases with an increase in pH; the difference being Δ8 °C at pH 3.5 and 4.5, Δ13 at 5.5 and Δ20 °C at pH 7.5 (Table 2). This indicates that the removal of disulfide bridges in VP is differently affecting the exposure of Trp residues and heme moiety to water upon unfolding. Regarding Trp exposure, the removal of S-S bridges has a greater effect at lower pH (3.5) where the SH groups are expected to be un-ionized than at pH 7.5 where more SH groups are expected to be negatively charged. By contrast, the removal of S-S bridges exhibits a more dramatic effect on heme at higher pH (7.5), where SH groups are expected to be ionized and likely to impart instability due to charge repulsion (Table 2).

To elucidate the structural basis of unfolding due to disruption of the environment (including electrostatic interactions) around heme, we subjected VP to spectral analysis using electronic absorption spectroscopy in the visible range (360 - 720 nm) in the absence and presence of TCEP (Fig. 4c). The heme moiety is buried inside a hydrophobic cleft between two protein domains, resulting in a Soret band absorbance peak around 400-412 nm. A decrease in absorption occurs due to exposure of heme upon unfolding to the polar solvent [27, 36]. Weak absorption bands in the 500-700 nm region are due to partial or complete electron transitions from porphyrin to the iron (ligand to metal) and are known as Q (α, β) and charge-transfer (CT) bands that are sensitive to the structural changes in the environment around the heme pocket. For example, these structural factors include H-bonding network and coordination between Fe^3+^ and proximal His and/or between Fe^3+^ and distal His. Both CT bands show high intensity in high-spin (more unpaired electrons) Fe^3+^-protein complexes and very low intensity in low-spin (less unpaired electrons) complexes [37]. For example, the CT1 band (600-652 nm) is sensitive to coordination between heme-Fe^3+^ and the protein [38] and a blue-shift of its wavelength depends on the capability of the ligand to donate electrons (imidazole > OH^−^> H_2_O). The CT1 band (640-652 nm) is found in high-spin (HS) 5-coordinate (5c) heme proteins (5^th^ coordinate covalent bond between iron and proximal His) and complete disappearance, reduced intensity and/or blue shift indicates low-spin (LS) 6-coordinate protein formed as a result of a 6^th^ coordination bond between Fe^3+^ and distal His. Furthermore, the concomitant appearance of α and β bands and red-shift of the Soret band indicates low-spin (LS) heme-protein coordination. Based on the published data, the λ_max_ and probable assignments of various bands are given in Table 3 (13, 14, 37].

Our results showed that in the absence of TCEP, VP showed prominent CT1 and CT2 bands whose intensity decreased in the order pH 4.5>5.5>3.5>7.5 with minor α bands and no β bands (Fig. 4c, solid line, Table 4). This indicates that VP with all 4 disulfide bridges intact is found in HS-form where H182 forms a 5c coordinate bond with Fe^3+^ on the proximal side and H_2_O is bound to Fe^3+^ on the distal side, leaving distal H53 free [Table 4; 13, 14]. By contrast, the spectra in the presence of TCEP are different from that in its absence (Fig. 4c, dotted line, Table 4). The CT2 band disappeared with concomitant appearance of α and β-bands. Interestingly, the intensity of CT1 bands at pH 3.5 and 4.5 decreased significantly, at pH 5.5 decreased slightly and at pH 7.5 increased significantly compared to VP in the absence of TCEP. In the absence of TCEP, the Soret band remained unchanged whereas it decreased with an increase in pH (Table 4). In the presence of TCEP with increasing pH, the blue-shift of the Soret band (Fig. 4c) is correlated with an increased intensity of the CT1 band (Fig. 4d) implying the formation of LS structure (Table 4). These results show that the elimination of disulfide bridges has a significant effect on the environment around the heme. Overall, the results given in Table 4 suggest that VP in the absence of TCEP is in the 6c mixed HS/LS form, likely to be coordinated by H_2_O and dominated by the HS form. By contrast, VP in the presence of TCEP is in the 6c mixed LS/HS form, likely to be coordinated by OH^−^ as a result of deprotonation of H_2_O and dominated by the LS form (Table 4). Moreover, based on the Soret band λ_max_ and intensity of CT1, Fe^3+^-heme at lower pHs (3.5 and 4.5) shows more LS behaviour than at pH 7.5. Importantly, the presence of CT1 bands in VP, in the presence of TCEP, further indicates the absence of a bis-His 6c LS configuration for heme-Fe^3+^ [13] and this effect is more pronounced at higher pH (5.5 and 7.5) than at lower pHs (3.5 and 4.5).

**Table 4.** Electronic absorption maxima data for VP at various pHs in the absence and presence of TCEP at 20 °C showing probable assignments of bands.

| 360-720 nm bands<br>VP conditions | **Soret (nm)** | **CT1 (nm)** | **α-band (nm)** | **β-band (nm)** | **CT2 (nm)** | **5<sup>th</sup> ligand (proximal)** | **6<sup>th</sup> ligand (distal)** | **Probable form** |
|---|---|---|---|---|---|---|---|---|
| **pH 3.5: - TCEP<br>+TCEP** | ↓↓406<br>↑419 | ↓641<br>↑635 | S573sh<br>↑↑579 | None<br>↑↑547 | ↓↓505<br>None | His<br>His | H<sub>2</sub>O⇆OH<sup>-</sup> +H<sup>+</sup><br>OH<sup>-</sup>, COO<sup>-</sup> | 6c, <sup>P</sup>HS + LS<br>6c, <sup>P</sup>LS + HS |
| **pH 4.5: - TCEP<br>+TCEP** | 406<br>419 | 639<br>635 | s577sh<br>574 | None<br>552 | 505<br>None | His<br>His | H<sub>2</sub>O⇆OH<sup>-</sup> +H<sup>+</sup><br>OH<sup>-</sup>, COO<sup>-</sup> | 6c, <sup>P</sup>HS + LS<br>6c, <sup>P</sup>LS + HS |
| **pH 5.5: - TCEP<br>+TCEP** | ↓406<br>↑↑↑412 | ↑641<br>↑↑636 | S573sh<br>↑↑↑579 | None<br>↑↑↑546 | ↓503<br>505 | His<br>His | H<sub>2</sub>O⇆OH<sup>-</sup> +H<sup>+</sup><br>OH<sup>-</sup>, COO<sup>-</sup> | 6c, <sup>P</sup>HS + LS<br>6c, <sup>P</sup>LS + HS |
| **pH 7.5: - TCEP<br>+TCEP** | ↓↓↓406<br>↑↑409 | ↓↓639<br>↑↑↑634 | s580sh<br>↑571 | None<br>↑533, 546 | ↓↓↓504<br>s505sh | His<br>His | H<sub>2</sub>O⇆OH<sup>-</sup> +H<sup>+</sup><br>OH<sup>-</sup>, COO<sup>-</sup> | 6c, <sup>P</sup>HS + LS<br>6c, <sup>P</sup>LS + HS |

Sh, minor peak or shoulder; None, no peak; s, small; P, predominantly; O, CT2 and β-bands may overlap; HS+LS, equilibrium mixture of HS and LS forms; 5c, 5-coordinated; 6c, 6-coordinated; HS, high spin; LS, low spin; arrows denote the decrease or increase in absorbance for that band.

### Thermal inactivation at pH 4

VP has two activities (LiP and MnP) corresponding to two active sites located on opposite sides of the heme (Fig. 1b). The LiP active-site is composed of LRET II pathway amino acids (W177 and Leu178) and the MnP active-site is composed of three acidic residues (E42, E46, D188). To identify from which active site the unfolding starts, we subjected VP to thermal inactivation using enzyme assays at pH 3.5 (optimum pH for LiP), pH 4.5 (optimum pH for MnP) and pH 4 (pH at which both LiP and MnP are active). At pH 3.5 and 4.5, LiP and MnP, respectively, showed different T_m_ for inactivation and T_opt_ (Table 5), which suggests that either the difference in activity is pH dependent, like the unfolding of secondary (Table 1) and tertiary (Table 2) structures, or the thermal inactivation starts from a LiP active-site. To choose between these alternatives, T_m_ and T_opt_ for both LiP and MnP were determined at pH (4) to remove the influence of pH (Fig. 5). The results conclusively showed that at pH 4, both LiP and MnP showed identical T_m_ for inactivation, T_m_ for Trp exposure and T_opt_ (Table 5). This indicates that the unfolding in VP does not start from either LiP or MnP active site but from some other common structure that is also involved in activity.

**Figure 5.**
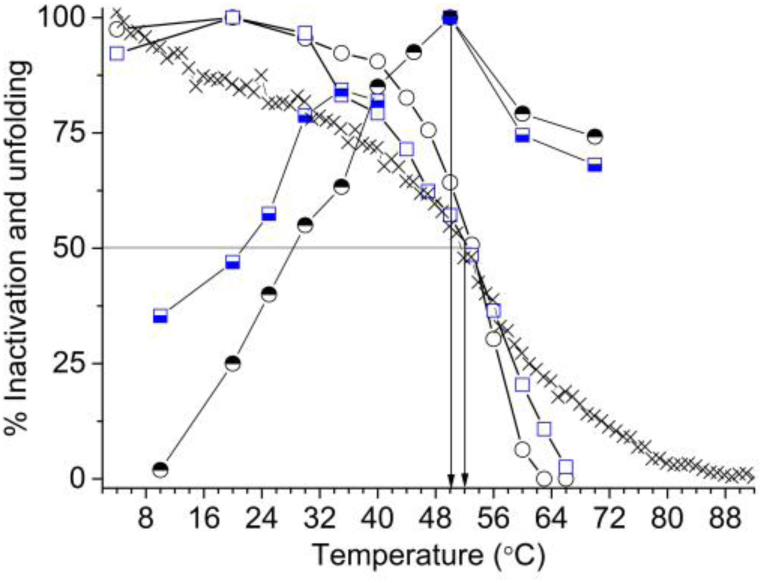
Thermal inactivation, thermal unfolding and T_opt_ of VP at pH 4. Open symbols, inactivation using enzyme assays; semi-open symbols, T_opt_; cross, unfolding using intrinsic Trp fluorescence. Black circle, LiP; blue square, MnP.

**Table 5.** Thermal inactivation of VP determined by MnP and LiP activity assays.

| **Conditions<br>Enzyme** | **T<sub>m</sub> (°C)<br>inactivation** | **T<sub>opt</sub> (°C)** | **T<sub>m</sub> (°C)<br>Trp exposure** |
|---|---|---|---|
| LiP, pH 3.5 | 42<sup>#</sup> | 40<sup>*</sup> | 51<sup>\$</sup> |
| LiP, pH 4.0 | 52<sup>^</sup> | 51<sup>^</sup> | 52<sup>*</sup> |
| MnP, pH 4.0 | 52<sup>^</sup> | 51<sup>^</sup> | 52<sup>*</sup> |
| MnP, pH 4.5 | 48<sup>#</sup> | 60<sup>*</sup> | 54<sup>\$</sup> |

<sup>\*</sup>Data under similar conditions is taken from [5]; <sup>\$</sup>data from Fig. 3; ^data from Fig. 5; <sup>#</sup>data from Fig. 6

### Thermal inactivation vs thermal unfolding using Soret band CD

Inactivation and unfolding at pH 4 indicated that unfolding may be initiated from a common point such as heme. However, the results of unfolding using Soret band absorption spectroscopy showed T_m_ at pH 3.5 and 4.5 (Table 2) to be higher than the T_m_ by inactivation (Fig. 6, Table 5) at similar pHs, implying that inactivation precedes leakage of water into the heme cavity. Compared to Soret band absorption spectroscopy, Soret band CD is very sensitive to slight perturbations of electrostatic interactions between heme and the protein as well as changes in environment, conformation and structures around heme [19, 39, 40]. To gain further insight into the unfolding initiation site, we subjected VP to Soret band CD at pH 3.5 and 4.5 and compared it with inactivation at similar pHs (Fig. 6). As expected, VP showed higher T_m_ for both inactivation and Soret band CD at pH 4.5 as compared to that at pH 3.5 (Fig 6). Interestingly, at both pHs, T_m_ (inactivation) were still lower than those determined by CD implying that the inactivation precedes disruption to the heme environment. At 15 °C, there was a slight increase in ellipticity in the case of pH 3.5 with a concomitant slight decrease in activity; however, there was no corresponding change at pH 4.5 (Fig. 6). Around 35 °C, corresponding to a spike in ellipticity, there was a loss of 20 and 40% activity at pH 4.5 and 3.5, respectively. These results indicate that inactivation and unfolding are not concurrent and that slight perturbations in heme-protein interactions result in greater activity loss.

**Figure 6.**
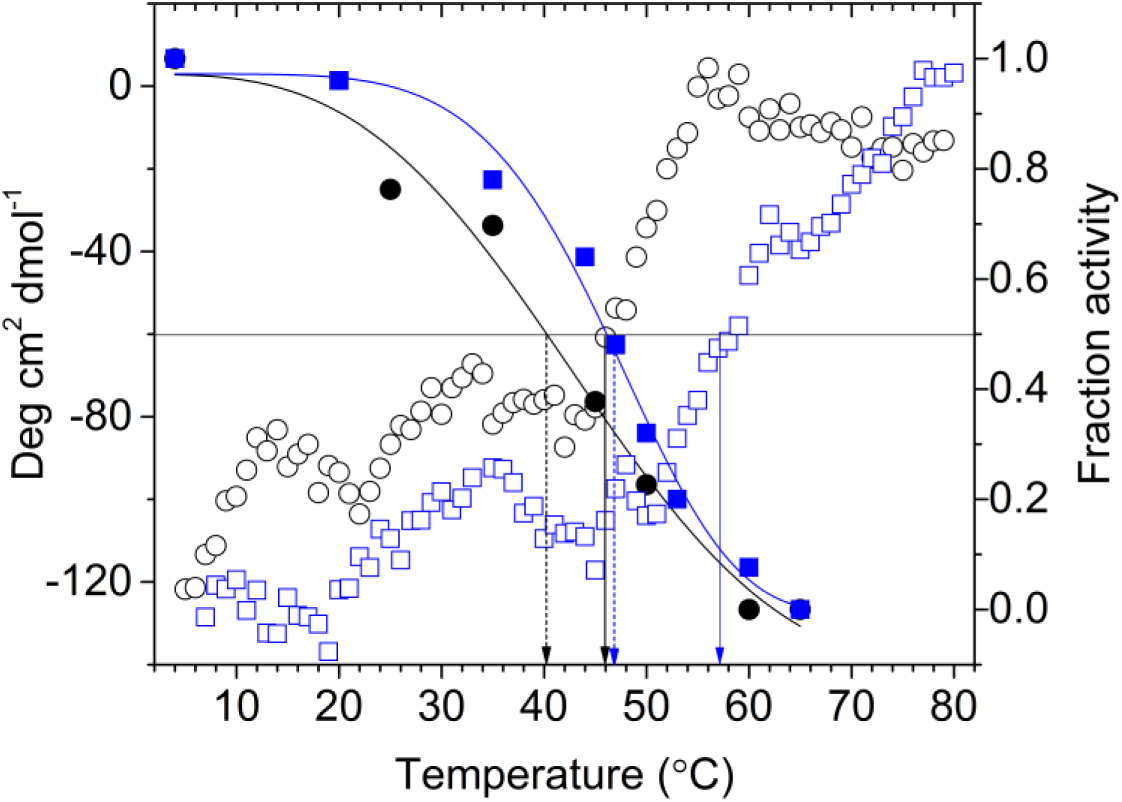
Unfolding and inactivation of VP as a function of temperature. Open symbols, CD in the Soret region; filled symbol, inactivation. Black circle, pH 3.5; blue square, pH 4.5.

### Analysis of electronic absorption spectra of VP at various temperatures

To gain insight into the structural basis for the enzyme thermal unfolding, spectra of VP were analysed for the appearance and disappearance of bands between 360 – 720 nm at increasing temperatures (Fig. 7, Table 6). During unfolding, the absence and presence of specific bands can indicate the ligation state (5c or 6c) of the heme iron due to breakage or formation of coordinate covalent bonds between Fe^3+^ and the amino acid side chains in the protein or between Fe^3+^ and small molecules (Table 3). In native VP, Fe^3+^ is coordinated to the proximal H182 whereas the distal side of the iron is generally bound to a small molecule such as H_2_O (HS-6c state). Changes in temperature can break the proximal Fe^3+^-His182 bond and/or form a new bond between Fe^3+^-His53 on the distal side of heme or deprotonation of H_2_O can occur (Table 3). Our results show that the native VP has a Soret band at 406 nm, a CT2 band around 505 nm and a CT1 band around 638 nm without prominent Q bands (α, β), suggesting it to be 6c-HS form, where the distal side of Fe^3+^ is liganded to H_2_O or OH^−^ (Fig. 7, black line; Table 6). During unfolding up to 45 °C, the Soret and both CT1 and CT2-bands remained constant with the appearance of an α band around 580 nm. Further increase in temperature from 45 to 60 °C progressively decreased the intensity of the Soret and CT2 bands whereas the CT1 band increased at 45 °C and then decreased with further increase in temperature. It is noteworthy that λ_max_ of CT1 shifted to 634 and 641 nm at 55 and 60 °C respectively (Fig. 7, Table 6). As all bands corresponding to CT1, CT2, β and α bands are present at higher temperatures, this indicates that both 6c HS and LS forms are present in thermal equilibrium [41]. A probable reason for the lack of a distinct β-band shoulder in the unfolded VP may be due to overlapping of CT2 and β bands whereas a dominant CT2 band can obscure a weaker β-band [37, 42]. A T_m_ of 52 °C was obtained for the concurrent disappearance of CT2 and Soret bands (Fig. 7, inset) which was higher than the T_m_ (48 °C) for inactivation at a similar pH (4.5) illustrating that loss in activity precedes the structural modification (bond breaking and forming) involving Fe^3+^ on the distal side. Furthermore, the T_m_ of 52 °C obtained during spectral analysis (Fig. 7, Table 6) is consistent with the T_m_ obtained during thermal melting at pH 4.5 (Fig. 3a, Table 2). These results indicate that neither the proximal His182–Fe³⁺ bond is broken nor a new distal Fe³⁺–His53 bond is formed during thermal unfolding. Instead, H₂O and OH⁻ are possible candidates for the sixth ligand of the heme iron, with the iron remaining predominantly in a six-coordinate, high-spin (6c-HS) state up to 55 °C (Tables 3 and 6).

**Figure 7.**
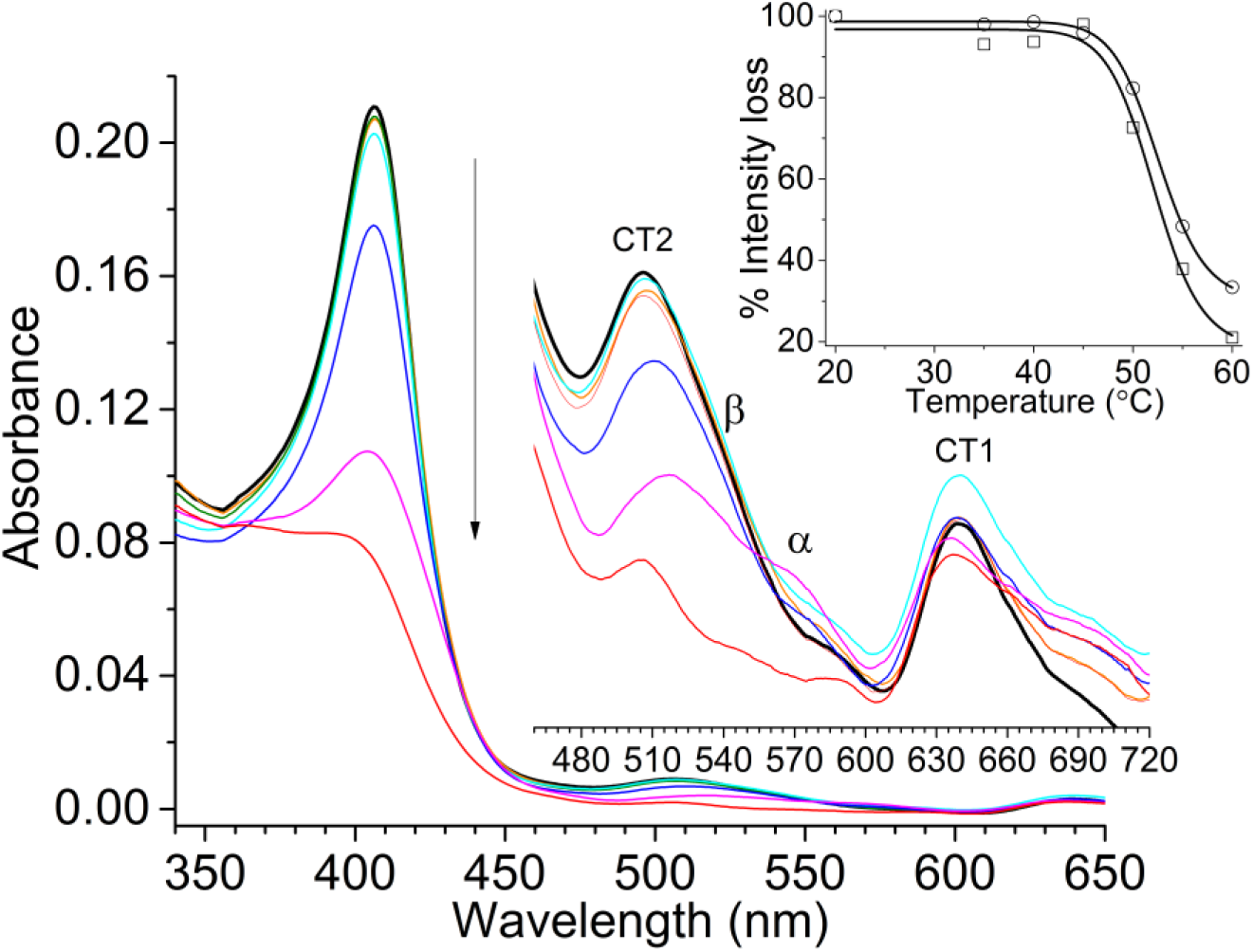
Spectral analysis of VP at various temperatures from 360-720 nm. Main figure, Soret band at various temperatures. Middle inset, charge-transfer (CT) and Q-bands (α, β) at various temperatures. Top inset, intensity loss of Soret (square) and CT2 (circle) bands as a function of temperature. The T_m_ corresponding to the loss of 50% intensity is 52 °C. Black, 20 °C; Orange, 35 °C; green, 40 °C; cyan, 45 °C; blue, 50 °C; magenta, 55 °C, red, 60 °C. The arrow shows the direction of temperature increase.

**Table 6.** Electronic absorption maxima for VP at various temperatures in pH 4.5 buffer showing probable assignment of bands.

| 360-720 nm bands<br>Temperatures (°C) | **Soret<br>(nm)** | **CT1<br>(nm)** | **α-band<br>(nm)** | **β-band<br>(nm)** | **CT2<br>(nm)** | **5<sup>th</sup> ligand<br>(proximal)** | **6<sup>th</sup> ligand<br>(distal)** | **Probable<br>form** |
|---|---|---|---|---|---|---|---|---|
| 20 | 406 | 638 | s577sh | None<sup>O</sup> | 505<sup>O</sup> | His | H<sub>2</sub>O⇆OH<sup>-</sup> +H<sup>+</sup> | 6c, <sup>P</sup>HS + LS |
| 35 | 406 | 639 | s580sh | None<sup>O</sup> | 508<sup>O</sup> | His | H<sub>2</sub>O⇆OH<sup>-</sup> +H<sup>+</sup> | 6c, <sup>P</sup>HS + LS |
| 40 | 406 | 637 | s580sh | None<sup>O</sup> | 506<sup>O</sup> | His | H<sub>2</sub>O⇆OH<sup>-</sup> +H<sup>+</sup> | 6c, <sup>P</sup>HS + LS |
| 45 | 406 | 638 | s580sh | None<sup>O</sup> | 507<sup>O</sup> | His | H<sub>2</sub>O⇆OH<sup>-</sup> +H<sup>+</sup> | 6c, <sup>P</sup>HS + LS |
| 50 | 406 | 636 | 573sh | None<sup>O</sup> | 510<sup>O</sup> | His | H<sub>2</sub>O⇆OH<sup>-</sup> +H<sup>+</sup> | 6c, <sup>P</sup>HS + LS |
| 55 | 404 | 634 | 570sh | s542sh<sup>O</sup> | 517<sup>O</sup> | His | H<sub>2</sub>O⇆OH<sup>-</sup> +H<sup>+</sup> | 6c, <sup>P</sup>HS + LS |
| 60 | None | 641 | s583sh | s542sh<sup>O</sup> | 506<sup>O</sup> | His | H<sub>2</sub>O⇆OH<sup>-</sup> +H<sup>+</sup> | 6c, <sup>P</sup>HS + LS |

Sh, minor peak or shoulder; None, no peak; s, small; P, predominantly; O, CT2 and β-bands may overlap; HS+LS, equilibrium mixture of HS and LS forms; 5c, 5-coordinated; 6c, 6-coordinated; HS, high spin; LS, low spin; arrows denote the decrease or increase in absorbance for that band.

### Localized structural responses around heme-adjacent regions revealed by MD simulation

Molecular dynamics simulations were used to evaluate localized structural responses around the heme-adjacent regions of VP-BA under thermal and structural perturbations. WT, noDistalCa, noProxCa, noSS, noSS+noDistalCa, and noSS+noProxCa systems were compared at 300 and 350 K (27 and 77 °C, respectively). The analysis focused on selected heme-adjacent regions, including Helix B, the distal side, proximal side, and Mn-associated region. Region-specific backbone RMSD values are summarized as mean ± SD over the 500 ns trajectory in Table 7. The heat-map summary showed that the proximal side and Mn-associated region generally exhibited larger RMSD values than the distal side, especially in systems lacking proximal Ca²⁺ (Fig. 8 a-f; Table 7). In WT at 300 K, the distal-side RMSD was 0.22 ± 0.05 nm, whereas the proximal-side and Mn-region RMSD values were 0.36 ± 0.09 and 0.35 ± 0.08 nm, respectively. In WT at 350 K, these values increased to 0.30 ± 0.15 nm for the distal side, 0.59 ± 0.18 nm for the proximal side, and 0.66 ± 0.22 nm for the Mn-associated region.

**Figure 8.**
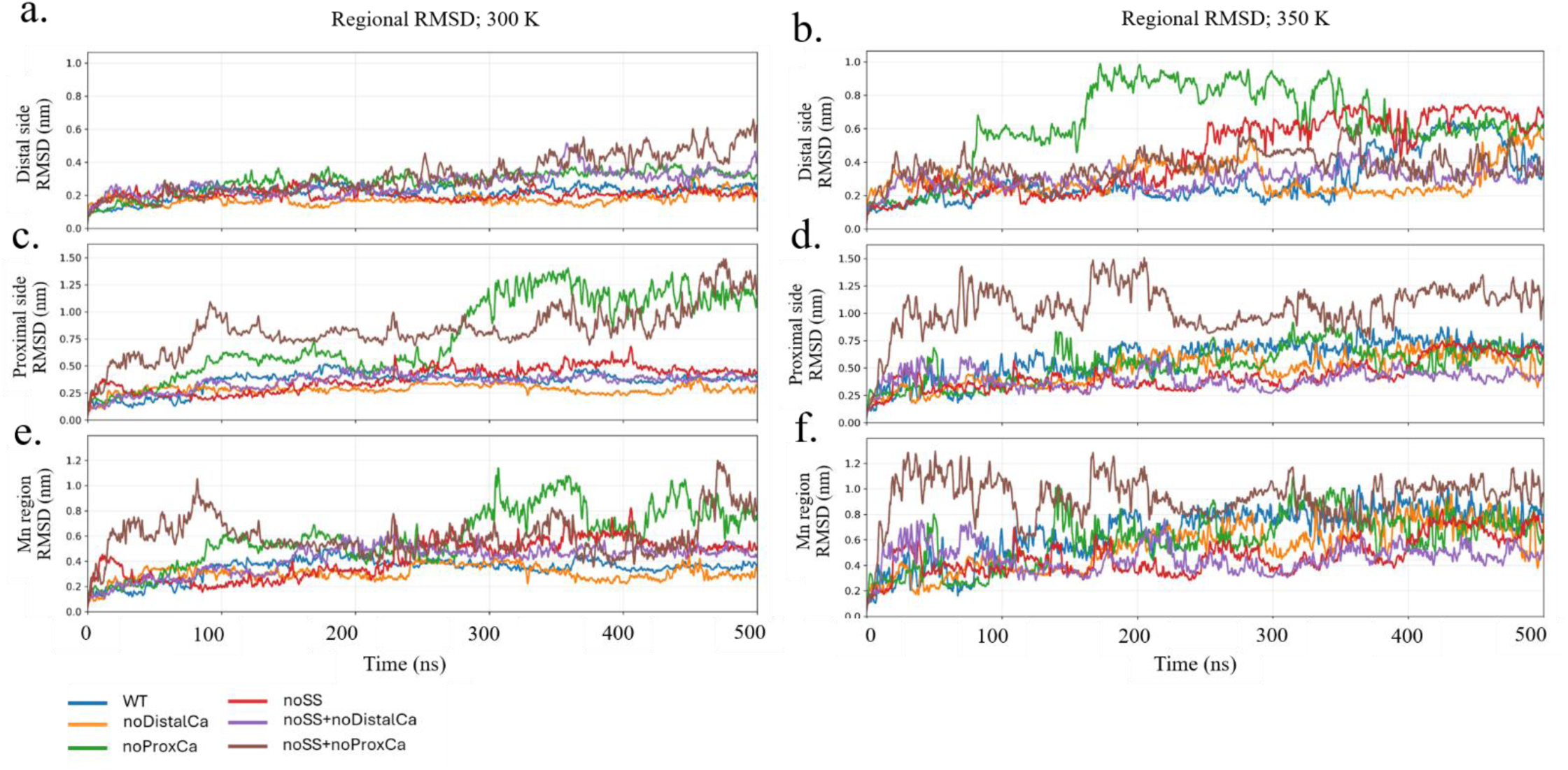
Region-specific structural deviations around heme-adjacent regions. (a and b) Distal-side backbone RMSD at 300 and 350 K. (c and d) Proximal-side backbone RMSD at 300 and 350 K. (e and f) Mn-region backbone RMSD at 300 and 350 K. RMSD values were calculated after global backbone fitting.

**Table 7.** Heat map showing RMSD values of selected heme-adjacent regions of VP under different MD conditions.

| **Conditions<br>Region** | **WT** | **no S-S** | **no distal Ca** | **no S-S and<br>no distal Ca** | **no Prox Ca** | **no S-S and<br>no prox Ca** |
|---|---|---|---|---|---|---|
| *300 K* |  |  |  |  |  |  |
| **Proximal** | 0.36<br>± 0.09 | 0.38<br>± 0.12 | 0.28<br>± 0.05 | 0.35<br>± 0.08 | 0.78<br>± 0.37 | 0.84<br>± 0.22 |
| **Mn-site** | 0.35<br>± 0.08 | 0.42<br>± 0.15 | 0.30<br>± 0.07 | 0.42<br>± 0.12 | 0.60 ± 0.23 | 0.60<br>± 0.17 |
| **Distal** | 0.22<br>± 0.05 | 0.20<br>± 0.03 | 0.17<br>± 0.04 | 0.28<br>± 0.07 | 0.29<br>± 0.07 | 0.32<br>± 0.12 |
| *350 K* |  |  |  |  |  |  |
| **Proximal** | 0.59<br>± 0.18 | 0.43<br>± 0.14 | 0.49<br>± 0.15 | 0.40<br>± 0.09 | 0.53<br>± 0.17 | 1.05<br>± 0.21 |
| **Mn-site** | 0.66<br>± 0.22 | 0.47<br>± 0.15 | 0.55<br>± 0.19 | 0.46<br>± 0.12 | 0.61<br>± 0.21 | 0.94<br>± 0.18 |
| **Distal** | 0.30<br>± 0.15 | 0.44<br>± 0.22 | 0.30<br>± 0.10 | 0.30<br>± 0.06 | 0.63<br>± 0.24 | 0.37<br>± 0.09 |

Low High; no S-S, C40-C126

At 300 K, the largest proximal-side RMSD values were observed in noSS+noProxCa (0.84 ± 0.22 nm) and noProxCa (0.78 ± 0.37 nm), whereas noDistalCa showed the lowest proximal-side RMSD value (0.28 ± 0.05 nm) (Fig. 8c; Table 7). The Mn-associated region showed a similar pattern, with elevated RMSD values in noProxCa (0.60 ± 0.23 nm) and noSS+noProxCa (0.60 ± 0.17 nm). At 350 K, noSS+noProxCa showed the largest regional deviations in the Mn-associated region and the proximal side chain. The proximal-side RMSD reached 1.05 ± 0.21 nm, with window-averaged values ranging from 0.92 to 1.18 nm (Fig. 8d; Table 7). The Mn-associated region in the same system also showed the highest RMSD, with a mean value of 0.94 ± 0.18 nm and window-averaged values ranging from 0.90 to 1.00 nm. In noProxCa, the distal-side RMSD increased from 0.29 ± 0.07 nm at 300 K to 0.63 ± 0.24 nm at 350 K, indicating a marked increase in positional deviation in this region at the higher temperature.

In addition, Helix B was further evaluated because of its location near the distal heme side (Fig. 9a-d). Compared with the proximal and Mn-associated regions, Helix B showed only moderate positional deviation across the simulated systems. At 300 K, Helix B RMSD ranged from 0.17 ± 0.04 nm in noDistalCa to 0.29 ± 0.07 nm in noProxCa. At 350 K, Helix B RMSD ranged from 0.12 ± 0.03 nm in WT to 0.30 ± 0.08 nm in noSS+noProxCa. Although several modified systems showed higher Helix B RMSD than WT, DSSP analysis showed that Helix B retained high α-helical occupancy throughout the simulations, with mean occupancy remaining above 91% in all systems at 350 K. Thus, Helix B showed limited secondary-structure loss compared with the larger regional deviations observed in the proximal and Mn-associated regions.

**Figure 9.**
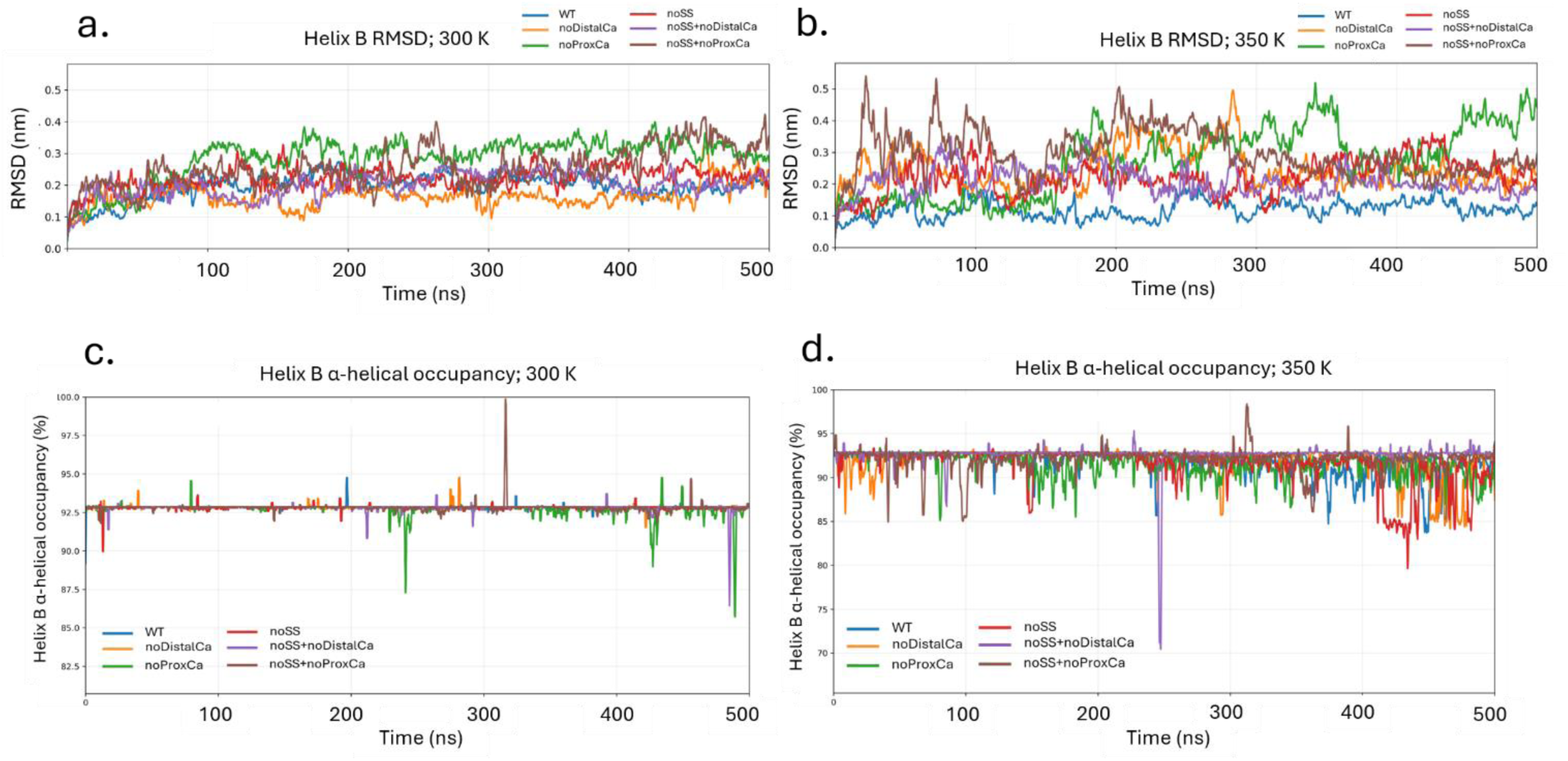
Analysis of Helix B positional deviation and α-helical occupancy during 500 ns MD simulations. (a and b) Corrected Helix B backbone RMSD at 300 and 350 K. (c and d) DSSP-derived Helix B α-helical occupancy at 300 and 350 K. Helix B RMSD was calculated after global backbone fitting, and α-helical occupancy was expressed as the percentage of Helix B residues assigned as α-helix over time.

The heme environment was further assessed by measuring the distances between heme Fe and the distal and proximal histidine residues (Fig. 10 a-d). The distal His53NE2–heme Fe distance was consistently longer than the proximal His182NE2–heme Fe distance in all systems. Across the full trajectories, the mean His53NE2–heme Fe distance ranged from 0.61 to 0.73 nm, whereas the mean proximal His182NE2–heme Fe distance ranged from 0.22 to 0.30 nm. At 300 K, WT showed a mean distal His53NE2–heme Fe distance of 0.66 ± 0.03 nm, while larger values were observed in noDistalCa (0.70 ± 0.07 nm), noProxCa (0.69 ± 0.05 nm), and noSS+noDistalCa (0.72 ± 0.06 nm) (Fig. 10a). At 350 K, WT showed a mean His53NE2–heme Fe distance of 0.66 ± 0.05 nm, whereas the highest mean His53NE2–heme Fe distance was observed in noDistalCa (0.73 ± 0.12 nm), followed by noSS+noDistalCa (0.71 ± 0.04 nm) (Fig. 10b). The largest transient excursion also occurred in noDistalCa at 350 K, where the distance reached 1.57 nm. The proximal His182NE2–heme Fe distance remained shorter and less variable than the distal His53NE2–heme Fe distance (Fig. 10c, d). At 300 K, WT showed a mean His182NE2–heme Fe distance of 0.22 ± 0.03 nm, while the other systems ranged from 0.23 ± 0.03 nm in noSS+noDistalCa to 0.25 ± 0.04 nm in noSS. At 350 K, WT showed the highest mean His182NE2–heme Fe distance among all systems (0.30 ± 0.05 nm), with the highest window-averaged value during 300–400 ns (0.34 ± 0.04 nm). The remaining 350 K systems showed lower mean proximal distances, ranging from 0.23 ± 0.03 nm in noSS+noDistalCa to 0.26 ± 0.05 nm in noDistalCa. Interestingly, in WT, the mean distal His53NE2–heme Fe distance remained similar between 300 and 350 K, whereas the proximal His182NE2–heme Fe distance increased more clearly at 350 K. In contrast, the largest distal His53NE2–heme Fe excursions were observed in noDistalCa at 350 K.

**Figure 10.**
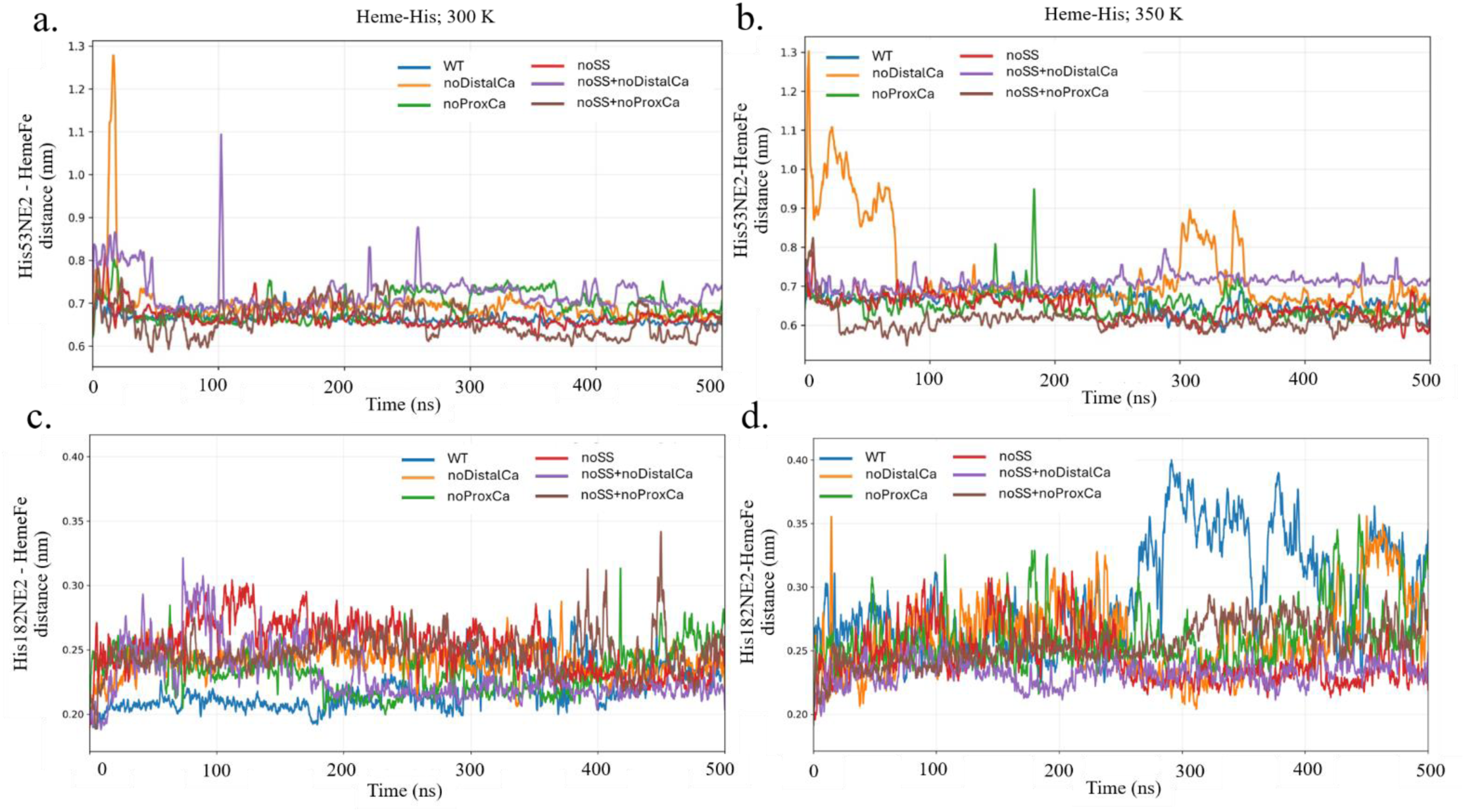
Heme-associated histidine–Fe distance dynamics during 500 ns MD simulations. (a and b) Distal His53NE2–heme Fe distance at 300 and 350 K. (c and d) Proximal His182NE2–heme Fe distance at 300 and 350 K. Distances are reported in nm.

Structural superpositions supported the trajectory-based results (Fig. 11a-f). The overall VP-BA fold remained broadly recognizable at both 300 and 350 K. Close-up views showed greater structural dispersion around the proximal heme and Mn-associated region, particularly at 350 K (Fig. 11b, c and 11e, f). This dispersion was most evident in the noProxCa and noSS+noProxCa systems, consistent with their elevated proximal-side and Mn-region RMSD values. In contrast, the heme group remained visually aligned across the superposed structures.

**Figure 11.**
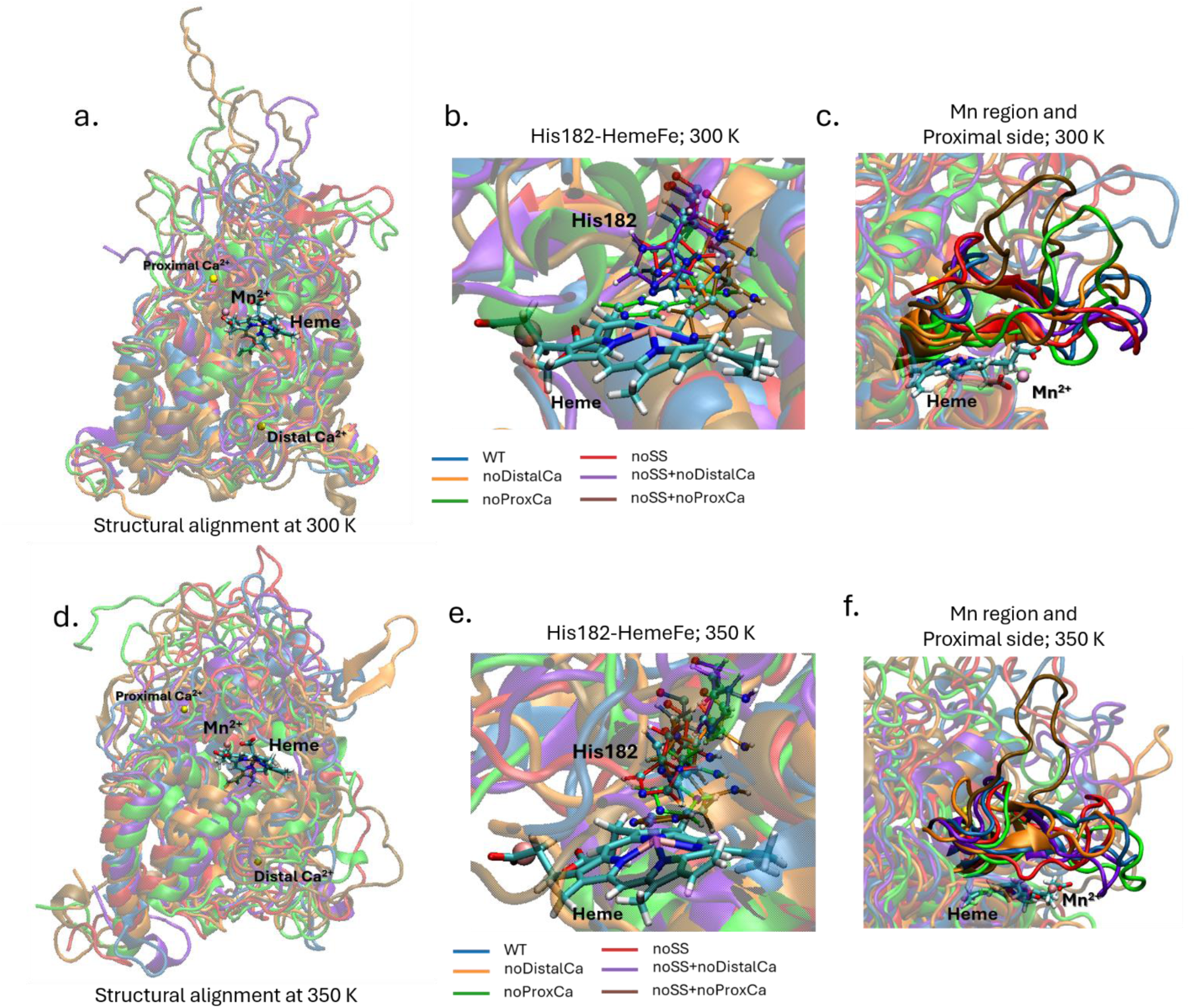
Structural superposition of final VP-BA conformations after 500 ns MD simulations. (a and d) Whole-structure superposition at 300 and 350 K. (b and e) Heme-pocket close-up showing the His182-containing proximal heme region. (c and f) Close-up view of the Mn/proximal-side region. Final structures from WT, noDistalCa, noProxCa, noSS, noSS+noDistalCa, and noSS+noProxCa simulations were superimposed.

## Discussion

The present study provides new insights into the thermal unfolding mechanism of hybrid VP-BA by combining multiple spectroscopic approaches with targeted molecular dynamics simulations. The experimental results reveal that thermal unfolding is strongly influenced by pH, temperature, and disulfide reduction, leading to structural changes in the heme environment, secondary and tertiary structures, and ultimately the catalytic activities of the enzyme. The complementary simulations, focused on the heme-adjacent region, identify localized destabilization associated with key structural elements and provide a mechanistic framework for understanding how local structural perturbations propagate into the global unfolding pathway.

### Removal of Disulfide bridges destabilizes the enzyme

Removal of disulfide bridges destabilizes both secondary (Table 1) and tertiary structures (Table 2) at acidic pHs, where the enzyme has optimum activity. MS data suggest that, out of a total of four S–S bonds, the disulfide bridges C40–C126 and C255–C321 are particularly susceptible to reduction (Supplementary Table 2). The C255–C321 bridge locks a short segment within Domain B away from the heme site, whereas the disulfide bond between C40–C126 appears vital, as it connects the loop immediately preceding Helix B (C40) to a distant loop (C126) within Domain A. The C8–C21 and C20–C291 disulfide bonds are located away from the heme center (Fig. 1).

### The unfolding of VP is pH-dependent

The denaturation of VP, determined by the loss of secondary structure, Trp and heme exposure to water, changes in the environment around heme and inactivation, was found to be pH dependent (Supplementary Fig. 2). Generally, the T_m_ values for denaturation followed a bell-shaped curve, indicating greatest stability around pH 4.5–5.5, with stability decreasing at pH 3.5 and 7.5. Interestingly, the T_m_ for inactivation was maximal at pH 4 (Supplementary Fig. 2), an intermediate pH between the optimal pH of LiP (3.5) and MnP (4.5). Detailed stabilities of native LiP, MnP and VP at various pHs and temperatures have not previously been reported. For example, previously, the secondary (far-UV CD) and tertiary (heme exposure) structures of MnP were found to be stable between pH 3.5 and 7.5 and unfolding increased sharply above and below this pH range [27]. In another study, *Pleurotus* VP showed the highest and lowest inactivation rates at pH 3 and 7.5, respectively; however, no studies were conducted between pH 4.0 and 5.5 [43]. It is noteworthy that in both studies recombinant and non-glycosylated enzymes were used, and incubations at all pHs were carried out at room temperature.

The evolution of charge-transfer bands at various pHs is shown in Fig. 4. At all pHs, VP showed prominent CT1 and CT2 bands, a minor α-band and no detectable β-band, consistent with a six-coordinate (6c) heme displaying mixed high-spin (HS) and low-spin (LS) character, with the HS form dominant (Table 4). While the Soret band showed a slight decrease in intensity at pH 7.5, the CT bands showed significant changes in intensity as a function of pH (Fig. 4, Table 4). Overall, the data are consistent with a VP heme environment in which Fe³⁺ is ligated to the proximal histidine and the sixth coordination position is occupied by H₂O or OH⁻ at the distal site. The CT and Q bands reported for *Pleurotus* recombinant VP at pH 3.5 [43], and the Soret, CT and Q bands reported for native VP-BA at pH 4.5 [13], were similar to those observed for VP-BA at the corresponding pHs, supporting a six-coordinate heme assignment with mixed HS/LS character and H₂O or OH⁻ as the likely sixth ligand (Table 4).

### The unfolding pathway of VP is complex and initiated by localized perturbation of the active-site environment

The unfolding pathway at different pHs showed that VP unfolds with at least three and four intermediate states between the fully folded (F) and fully unfolded states at pH 4.5 and 3.5, respectively (Fig. 12). At both pHs, unfolding is initiated by a loss of activity. However, at pH 3.5, inactivation is followed by loss of secondary structure and ends with Trp exposure, whereas at pH 4.5, inactivation is followed by heme exposure and ends with loss of secondary structure and heme disruption (Fig. 12). It is noteworthy that, although unfolding is initiated by loss of activity, the results indicate that inactivation does not originate specifically from either the MnP or LiP active site (Section 3, Table 5). Furthermore, activity loss precedes detectable heme disruption or heme exposure (Section 4, Fig. 12), indicating that early functional inactivation does not require extensive structural disruption of the heme environment. Subtle perturbations within the heme pocket may nevertheless contribute to early inactivation, a possibility explored by the MD simulations below.

**Figure 12.**
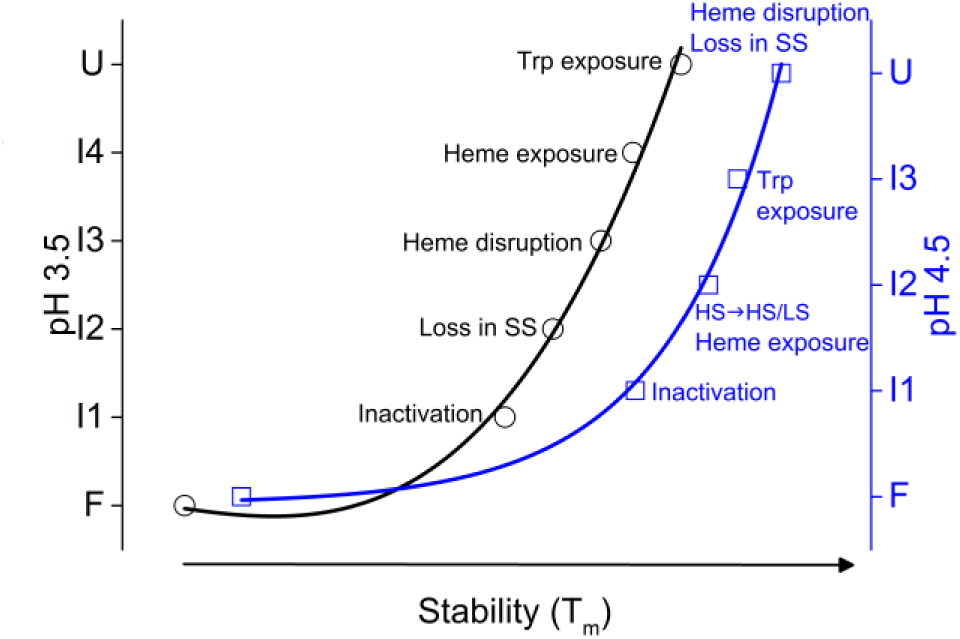
Stability vs unfolding pathway of VP at pH 3.5 and 4.5. The model shows the inactivation and unfolding of various structures in VP as determined by different techniques. Folded, F; unfolded, U; SS, secondary structure; HS, high-spin; HS/LS, mixture of high and low spin forms. I1-I4, various intermediate states along the unfolding pathway.

Consistent with the spectroscopic results, the MD simulations support the experimental observation that VP-BA destabilization does not occur as a single uniform unfolding event. Instead, enzyme inactivation, heme-environment perturbation, tertiary-structure change and secondary-structure loss appear to involve distinct intermediate states. Similar non-cooperative or region-dependent unfolding behavior has been reported for other heme proteins and peroxidases [18, 19, 20, 27]. Rather than identifying the initial site of global unfolding, the simulations identify heme-adjacent structural elements that exhibit localized structural deviations, providing a structural context for interpreting the experimentally observed unfolding behavior. The present MD results are also consistent with studies showing that protein destabilization under thermal or physicochemical stress can begin in localized flexible or functionally sensitive regions before global unfolding becomes apparent [44]. Consistent with this interpretation, the RMSD heat map (Table 7) and regional RMSD analysis indicate that the proximal side and Mn-associated region generally exhibited larger deviations than the distal side, particularly in WT at 350 K (77 °C) and in systems lacking proximal Ca²⁺ and/or the C40–C126 disulfide-supported scaffold. This pattern is structurally reasonable because Class II fungal peroxidases contain an integrated heme-adjacent framework composed of the heme cofactor, Mn-binding site, Ca²⁺ sites and surrounding structural elements [45, 46, 47]. In VP and MnP, the Mn-binding region is functionally coupled to the heme edge and heme propionate environment, which may help explain why perturbations around the proximal/Mn-associated framework were prominent in the simulations [45, 46].

### Proximal side calcium and C40-C126 disulfide bridge influence global stability

For WT, the proximal and Mn-associated regions showed stronger local deviation than the distal side at both temperatures. However, this should be interpreted cautiously. At 300 K, the observed changes likely reflect native relaxation rather than thermal unfolding. At 350 K, the proximal/Mn-associated framework appeared to be the main thermally sensitive heme-adjacent region. The modified systems further suggest that proximal Ca²⁺ and the C40–C126 disulfide-supported scaffold contribute to the local organization of the proximal/Mn-associated framework. Removal of proximal Ca²⁺ increased the RMSD of both the proximal side and Mn-associated region, and the combined noSS+noProxCa system produced the strongest deviations, especially at 350 K. Therefore, proximal Ca²⁺ and the disulfide-supported scaffold are best described as helping maintain the local structural organization of this region.

One important point is the behavior of noProxCa at 350 K (77 °C). Although the proximal-side RMSD was lower at 350 K than at 300 K (27 °C), the distal-side RMSD increased markedly, from 0.29 ± 0.07 nm to 0.63 ± 0.24 nm. This suggests that the lower proximal RMSD does not indicate improved stability. Instead, removal of proximal Ca²⁺ likely perturbed the heme-adjacent structural network, although RMSD alone cannot establish that the perturbation was redistributed from one region to another. The high global RMSD of noProxCa at 350 K further indicates that the system remained structurally affected despite the lower proximal-side RMSD. The distal region was also relatively less perturbed than the proximal/Mn-associated framework in WT and in several modified systems, but this trend was not universal. In noProxCa at 350 K, the distal side showed substantial positional deviation, and noSS at 350 K also showed elevated distal-side deviation. Therefore, the distal region should not be described as uniformly stable under all perturbations. Rather, it appears generally less responsive than the proximal/Mn-associated framework but can become perturbed under specific structural conditions. Collectively, the data suggest that proximal Ca²⁺ and the C40–C126 disulfide bridge help maintain the local structural organization of the proximal/Mn-associated heme-adjacent framework, potentially contributing to the overall stability of the enzyme.

### The distal calcium-binding region contributes to the unfolding pathway

Two Ca²⁺ ions are present in the X-ray structures of Class II peroxidases [3, 16, 48], including VP (Fig. 1). Previous studies have also shown that the thermal stability of Class II peroxidases is influenced by both Ca²⁺ ions ([49]. Our results (Table 8) showed that, relative to untreated native VP (Ca:Fe ratio, 2.3), heating VP to 60 °C in pH 5.5 buffer reduced the Ca:Fe ratio to 0.92, consistent with substantial calcium loss. The proximal Ca²⁺ is tightly bound, whereas the distal Ca²⁺ is more loosely bound (16, 24] and has been reported to be released upon heating at around 33 °C [23]. The distal Ca²⁺ has been suggested to stabilize Helix B (Fig. 1, turquoise), which contains the distal His (23, 48]. Indeed, introduction of a disulfide bond (A49C/A61C) around the distal Ca²⁺-binding site in *P. eryngii* VP increased its T₅₀ by 3 °C, without substantially affecting Ca²⁺ binding [50]. The release of distal Ca²⁺ is thought to increase the flexibility of this region, potentially allowing the distal His nitrogen to coordinate the heme iron. Such coordination can inhibit activity by restricting access of H₂O₂ to the heme iron [24]. The present MD simulations refine this model by suggesting that increased flexibility is expressed primarily as localized movement of the distal His53 region rather than sustained unfolding of Helix B.

**Table 8.** Calcium content in VP under different conditions.

| **Sample and conditions** | **Ca:Fe ratio** |
|---|---|
| Native VP, no treatment | 2.3 |
| Heated 20-60 °C (pH 5.5) | 0.92 |
| Heated 20-60 °C (pH 7.5) | 2.5 |

However, the MD data do not support a simple model in which Helix B undergoes sustained secondary-structure unfolding first. Although Helix B showed some positional displacement, DSSP analysis indicated that it retained a high α-helical occupancy. Therefore, Helix B may participate in local heme-adjacent movement, but it was not a site of extensive secondary-structure loss during the 500 ns simulation window. Instead, the simulations support a model in which modest displacement of the distal His53 and proximal His182 regions may perturb the heme environment and contribute to enzyme inactivation without requiring extensive unfolding of Helix B. This distinction is important because RMSD-based positional deviation and DSSP-defined secondary-structure loss represent different structural events.

### His53 is associated with distal Ca^2+^ removal

The two Ca²⁺ sites also appear to have different local effects. Proximal Ca²⁺ removal mainly affected the proximal/Mn-associated framework, whereas distal Ca²⁺ removal was more closely associated with transient perturbation of the distal His53–heme Fe distance. Thus, the present simulations suggest that distal Ca²⁺ helps preserve local heme-adjacent geometry, although its effects on global fold stability are less clear. Previous studies on manganese peroxidase and lignin peroxidase have shown that calcium depletion perturbs the heme environment and is associated with enzyme inactivation and altered spectroscopic properties [14, 23, 24]. The His–heme Fe distance analysis provided a more localized view of heme-pocket perturbation. In the WT simulations, increasing the temperature from 300 to 350 K did not markedly change the mean distal His53NE2–heme Fe distance. However, distal His53–heme Fe excursions were most evident in noDistalCa, especially at 350 K, indicating that distal Ca²⁺ depletion affects the distal heme-side environment. These transient increases in the His53–heme Fe distance suggest enhanced mobility of the distal histidine rather than large-scale structural disruption of Helix B. Such localized movements of His53 may facilitate the proposed water-mediated His53···H₂O···Fe interaction inferred from the spectroscopic data. The distal histidine is important for peroxide activation and acid–base catalysis, while the proximal histidine acts as the axial ligand that tunes the electronic structure of heme Fe [49, 51]. Perturbation of these histidine–heme relationships can therefore help explain why heme-related spectroscopic changes may occur before extensive secondary-structure loss. This agrees with spectroscopic studies showing that changes in the heme cavity and Fe coordination state can report local structural rearrangement before complete denaturation of peroxidases [24, 27, 38].

The proximal His182–heme Fe distance remained shorter overall than the distal His53–heme Fe distance but increased most clearly in WT at 350 K. Specifically, in WT, the His182NE2–heme Fe distance increased from 0.22 ± 0.03 nm at 300 K (27 °C) to 0.30 ± 0.05 nm at 350 K (77 °C), whereas heating from 300 to 350 K did not markedly change the mean distal His53–heme Fe distance. This indicates that heat alone did not strongly increase His53–heme Fe separation in the native Ca²⁺-bound structure. These results suggest that heat can perturb the proximal heme linkage even without Ca²⁺ removal or disulfide disruption. Such a response is relevant because the proximal histidine–heme interaction is central to heme electronic tuning and peroxidase reactivity [47, 51]. Recent MD work on Class II peroxidases also supports the usefulness of heme-adjacent distance and orientation analyses for interpreting heme-centered spectroscopic behavior [32].

Based on spectroscopic evidence, it has previously been proposed that the distal His forms a low-spin bis-His hexacoordinated complex with the heme Fe [24]. However, contrary to the earlier proposal that the distal His directly coordinates the heme iron (16, 24], our spectroscopic results are consistent with distal His53 being indirectly associated with the predominantly high-spin Fe³⁺ through a bridging water molecule (Fig. 7, Table 6). This difference may reflect the experimental conditions, as earlier studies on Class II peroxidases were largely performed at pH values above 7, whereas the present study was conducted primarily under acidic conditions (pH 3.5–5.5). At higher pH, distal His53 may be more able to coordinate the heme iron directly, whereas at acidic pH, protonation of the imidazole group would be expected to make direct coordination less favorable and a water-mediated interaction more plausible. Similar observations were reported by [13], who observed predominantly high-spin Fe³⁺ species following removal of distal Ca²⁺ at pH 4.5. The increased His53 mobility observed in the noDistalCa simulations is consistent with this interpretation and provides a possible structural basis for the proposed water-mediated interaction under acidic conditions. This interaction could contribute to impaired H₂O₂ access or processing and early enzyme inactivation before major tertiary or secondary structural changes become apparent (Fig. 12).

### Future Directions

Building on previous protein-engineering studies of Class II peroxidases, future work could use site-directed mutagenesis to investigate whether targeted modifications of calcium-associated structural regions and the C40–C126 disulfide-supported scaffold can improve VP-BA thermal stability without compromising catalytic activity. Such studies could combine activity-based thermal-inactivation measurements with spectroscopic monitoring of structural changes to determine whether increased resistance to inactivation corresponds to delayed unfolding or altered unfolding pathways. Further investigation of the distal His53 region could also test the proposed water-mediated interaction under acidic conditions.

## Conclusion

Together, the findings demonstrate that thermal inactivation and structural unfolding of VP-BA follow distinct, pH-dependent trajectories. The differences between pH 3.5 and 4.5–5.5 show that catalytic activity can be lost before extensive structural disruption, with the sequence of subsequent changes depending on pH. Thus, functional inactivation cannot be equated directly with global unfolding.

The MD simulations highlight the sensitivity of the heme-adjacent framework to thermal and structural perturbations, particularly when proximal Ca²⁺ removal is combined with disruption of the Cys40–Cys126 disulfide-supported scaffold. Distal Ca²⁺ removal also increases the mobility of the His53 region and transiently alters its distance from heme Fe. Considered alongside the spectroscopic findings, these observations are consistent with a possible water-mediated His53···H₂O···Fe interaction that may contribute to the early loss of catalytic activity. Overall, the combined experimental and computational findings provide a framework for understanding how pH, Ca²⁺ binding and disulfide-supported structural organization influence the functional stability and thermal unfolding of this hybrid Class II peroxidase.

## Materials and Methods

VP-BA was purchased, processed and further purified as described previously [5, 32]. The protein concentration of VP was determined spectrophotometrically using the extinction coefficient [mg mL^−1^] of 1.78 at 407 nm. All other reagents are from Sigma-Aldrich and were of analytical reagent (AR) grade.

### Bioinformatic analysis

Multiple alignment of amino acid sequences from VP-BA and *Pleurotus eryngii* (VP-PE) were constructed using CLUSTAL-Omega, v1.1.0 (http://www.ebi.ac.uk/Tools/msa/clustalo/) [52]. *Ab initio* structure of VP from *Bjerkendera adusta* (Genbank: ABQ44529.1) after removing the signal peptide was built using Alphafold 3 available at https://alphafoldserver.com/ [53]. Protein structures were analyzed and visualized using ChimeraX available at https://www.rbvi.ucsf.edu/chimerax [54].

### Mass spectrometry for the identification disulfide bridges

Versatile peroxidase (VP) (50 µL at 1.6 mg mL⁻¹) prepared in 20 mM sodium acetate buffer (pH 4.0) was treated with 1.5 µL of 0.7 M tris(2-carboxyethyl)phosphine (TCEP, pH 4.0) to obtain a final reducing agent concentration of 20 mM. For selective identification of disulfide-bonded cysteines, VP was first incubated with 20 mM TCEP, which resulted in loss of enzymatic activity, and was subsequently treated with iodoacetamide to alkylate all free cysteine residues (i.e., all cysteines assuming TCEP reduction had gone to completion). This step generates carbamidomethylated cysteines (CAC), indicative of all cysteines, including those that are non-disulfide linked in the native VP, as well as those rendered free by TCEP pre-treatment. In parallel, non-reduced (i.e., native/control) VP was alkylated with iodoacetic acid (65 mM), to bind any free cysteines (i.e., not disulfide-bound in the control/non-reduced VP, while disulfide linked cysteines are non-modified). Proteins were then separated by SDS-PAGE, and VP bands were excised. Both reduced VP (+TCEP) and native VP (–TCEP) samples were analysed by LC/ESI-MS/MS following tryptic digestion. Mass spectrometric data were acquired on an LTQ-FT mass spectrometer and analysed at the level of tryptic peptides. Sequence numbering corresponds to the versatile peroxidase RBPa precursor from *Bjerkandera* sp. B33/3, as deposited in the NCBI database (accession number gi|28864168).

### Thermal unfolding using intrinsic tryptophan fluorescence

Thermal unfolding of VP-BA (0.20 mg mL^−1^) was monitored in 0.1 M tartaric acid/NaOH, pH (2.5 – 5.5) and HEPES/NaOH, pH 7.5 buffers in the absence and presence of 20 mM TCEP/NaOH (pH 3.5, 4.5, 5.5 or 7.5), using 0.2 mL capacity 1-cm path length quartz cuvette and Perkin-Elmer LS 50B fluorescence spectrofluorometer connected with a Peltier temperature controller. The protein solution was excited at 295 nm and a spectrum was recorded from 300 – 400 nm at 4 ᵒC. The protein was then subjected to thermal unfolding from 4 – 94 ᵒC at a ramp speed of 1.1 °C min^−1^ and monitored at an emission wavelength of 336 nm with excitation at 295 nm. After cooling to 4 °C, another spectrum was recorded to determine the spectral intensity and shift due to unfolding. The reversibility of unfolding was checked by repeating a second thermal scan from 4 – 94 °C. For all fluorescence experiments, excitation and emission slits were kept at 5 nm. All spectra were acquired as an average of three scans, at a scan rate of 25 nm min^−1^ [55, 56].

### Thermal unfolding using Soret band electronic absorption spectroscopy

Thermal disruption of the VP-BA (0.13 mg mL^−1^) heme structure was carried out using a dual-beam Cary300Bio UV-Vis spectrophotometer connected to a temperature controller under similar conditions as described for fluorescence experiments. A quartz cuvette of 0.3 mL capacity and 1-cm path length was used. The spectrum of the VP-BA solution was recorded from 350 – 800 nm (600 nm min^−1^) at 20 °C. The protein was then subjected to thermal unfolding from 20 – 80 °C at a ramp speed of 1.1 °C min^−1^ and monitored at 407 nm. The reversibility of unfolding was checked by repeating a second thermal scan from 20 – 80 °C. For all Soret band experiments, slits were kept at 2 nm [17, 27, 43]. Additionally, the spectra (350 – 800 nm) of VP were also recorded at various temperatures (20, 35, 40, 45, 50, 55 and 60 °C) in pH 4.5 buffer. The decrease in the absorbance of the Soret and charge-transfer (CT1) bands were plotted as a function of temperature and T_m_ was determined (T_m_ corresponds to 50% decrease in intensity).

### Thermal unfolding of secondary structure using far-UV CD spectroscopy

Secondary structure unfolding of VP (0.05 mg mL^−1^) was carried out using a JASCO spectropolarimeter (J-810) connected to a Peltier temperature controller under slightly different conditions from those described for fluorescence experiments. Chiral tartaric acid buffer was replaced with 20 mM sodium acetate/acetic acid buffers, and a 0.3-mL capacity rectangular quartz cuvette of 0.1-cm path length was used. The instrument was calibrated with *D*-10-camphorsulfonic acid, and under all conditions, high-tension voltage (HTV) was never allowed to exceed 600 volts. Thirty spectra of the protein solution were accumulated from 200 – 260 nm at 5 °C and averaged. The protein was then subjected to thermal unfolding from 5 – 90 °C at a ramp speed of 1.1 °C min^−1^ and monitored at 222 nm. After cooling to 5 °C, another thirty spectra were accumulated to determine an increase in ellipticity due to unfolding. The reversibility of unfolding was checked by repeating a second thermal scan from 5 – 90 °C. Corresponding buffer scans were subtracted from all experimental spectra and melting curves. All spectra and melting curves were smoothed using the JASCO Software. The following parameters were used for all experiments. Band width, 1 nm; response, 1 sec; data pitch, 0.5 nm; scan-speed, 100 nm min^−1^ [56, 57]. The raw data (mdeg) were converted to molar residue ellipticity (MRE) as follows:

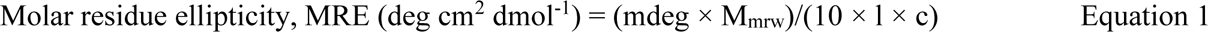

Where M_mrw_, mean residue weight (molecular weight of VP/total number of amino acids −1, 36268.5/344); l, path length (0.1 cm); c, VP concentration (0.05 mg mL^−1^).

Far-UV spectra were analyzed at pH 3.5, 4.5 and 5.5, before and after thermal unfolding, for determination of content of various secondary structures (helices, β-structures and random coil). CDNN Software (supplied by Dr. Gerald Böhm, Institut für Biotechnologie, Martin-Luther Universität Halle-Wittenberg and available at http://gerald-boehm.de/download/cdnn) was used for analysis of the secondary structure data.

### Thermal disruption of heme using CD in the Soret region

The disruption of heme in VP was monitored as a function of temperature at pH 3.5 (404 nm) and pH 4.5 (407 nm). All experimental conditions were similar to those described above for far-UV CD except for the following changes. Protein concentration, 0.45 mg mL^−1^; buffer, 50 mM sodium acetate/acetic acid; path length, 1 cm. The raw data were converted to MRE as described in Equation 1 (l, 1 cm; [VP], 0.45 mg mL^−1^) [19, 39, 40, 58].

### LiP and MnP activities as a function of temperature

Thermal inactivation of LiP and MnP were determined by incubating appropriate amounts of VP in 0.1 M tartaric acid/NaOH, pH 4 buffer at various temperatures for 10 min each. The enzyme solutions were then immediately cooled on ice and the remaining LiP and MnP activities were determined at 25 ᵒC as described previously [5]. The optimum activities (T_opt_) for both LiP and MnP were determined by assaying the enzymes at various temperatures in 0.1 M tartaric acid/NaOH, pH 4 buffer.

### Inductively coupled plasma (ICP) mass spectrometry (MS)

Analysis using ICP-MS was carried out to determine the calcium:iron ratio in VP that has been heated in 50 mM tartaric acid/NaOH, pH 5.5 buffer from 20-60 °C in a cuvette at 1 °C min^−1^ along with a control without heating. The samples were then dialyzed repeatedly to remove buffer components using 10 kDa cut-off Millipore concentrators and finally concentrated to ∼ 0.85 mL. The samples along with the last filtrate (control) were then heated in nitric acid (final concentration, 2 M) for 48 h at 90 °C to hydrolyse protein followed by centrifugation to remove particulate material. The amounts of calcium and iron were determined in triplicate with a Perkin Elmer, NexION 300D quadrupole-based ICP-MS instrument equipped with a cross-flow nebulizer [59].

### Molecular dynamics simulation (MDS)

A holo structural model of versatile peroxidase from *Bjerkendera adusta* (VP-BA), containing the protein chain, heme, structural calcium ions, and the Mn-associated site, was used as the starting structure. In the working model, the catalytically relevant distal and proximal histidines corresponded to His53 and His182, the distal and proximal structural calcium ions to CAL1351 and CAL1352, respectively, and the Mn-associated site to residue 1328. The Cys40–Cys126 disulfide bond was selected for MDS because MS data following 20 mM TCEP exposure showed its complete reduction and proximity to the heme centre. In contrast, Cys20–Cys291 was partially reduced and Cys8–Cys21 remained intact, while both (together with Cys255–Cys321) are distant from the heme (Supplementary Table 2). Six structural states were prepared: the holo resting-state reference (WT), distal-Ca-depleted (noDistalCa), proximal-Ca-depleted (noProxCa), disulfide-disrupted (noSS), distal-Ca-depleted plus disulfide-disrupted (noSS+noDistalCa), and proximal-Ca-depleted plus disulfide-disrupted (noSS+noProxCa). Each state was simulated at 300 K and 350 K, yielding 12 systems in total. To preserve native-like coordination geometries during comparative unfolding simulations, key heme-, Mn-, and Ca-associated distances were maintained during production MD using the GROMACS pull code in harmonic distance-restraint mode.

All simulations were carried out in GROMACS 2025.1 [60]. Twelve simulation systems were prepared by combining six structural states with two temperatures, 300 and 350 K (27 and 77 °C). All systems were parameterized using the CHARMM36-jul2022 force field [61] with the TIP3P water model [62, 63]. Protein topology was generated using gmx pdb2gmx with the CHARMM36 force field and TIP3P water model. During topology generation, standard force-field protonation states were applied. All simulations were performed using fixed protonation states. To ensure direct comparability across conditions, all systems were built in a triclinic box using the same initial box definition as the intact holo system. Each system was solvated with TIP3P water and neutralized with Na⁺ and Cl⁻ ions, followed by addition of NaCl to a final concentration of 0.15 M. Periodic boundary conditions were applied in all directions (pbc = xyz). Covalent bonds involving hydrogens were constrained with LINCS [64], enabling a 2 fs timestep. Long-range electrostatics were treated using particle-mesh Ewald (PME) [65] with 1.0 nm short-range cutoffs for Coulomb and Lennard–Jones interactions. Energy minimization was performed using the steepest-descent algorithm [66] until the maximum force was below 1000 kJ mol⁻¹ nm⁻¹. The minimized systems were equilibrated for 1 ns under the NVT ensemble at either 300 or 350 K, followed by 1 ns NPT equilibration at 1 bar. Temperature coupling was performed using the velocity-rescaling thermostat [67], and pressure coupling during NPT equilibration and production simulation was performed using the Parrinello–Rahman barostat [68] with isotropic pressure coupling. Production MDS was carried out for 500 ns for each condition using GROMACS 2025.1. A 2 fs integration time step was used, corresponding to 250,000,000 steps per production simulation. Short-range nonbonded interactions were treated using the Verlet cutoff scheme with a 1.2 nm cutoff. Long-range electrostatic interactions were calculated using the particle-mesh Ewald method. Bonds involving hydrogen atoms were constrained using the LINCS algorithm. GPU acceleration was used for short-range nonbonded interactions, PME calculations, bonded interactions, and coordinate updates where supported.

Trajectory post-processing was performed uniformly for all systems. Periodic boundary condition artifacts were corrected using the protein as the centering group, and centered trajectories were used for all comparative analyses. Final structural snapshots at 500 ns were exported for structural inspection and alignment. Global structural responses were evaluated from backbone RMSD, radius of gyration, and total α-helical residue count. Local structural responses were evaluated using predefined residue regions: Helix B, residues 41–54; distal side, residues 41–84; proximal side, residues 182–205; disulfide-supported region, residues 35–45 and 121–131; and Mn region, residues 182–193. Helix B α-helical occupancy was calculated from secondary-structure assignments across the trajectory and expressed as the percentage of residues in the Helix B region assigned as α-helix at each time point. Heme–histidine distances and metal-site coordination distances were extracted from the processed trajectories and pull-coordinate outputs. One 500 ns production trajectory was generated for each condition.

To identify local unfolding-prone segments, region-specific backbone RMSD values were calculated for Helix B, the distal-side region, the proximal-side region, the Mn-associated region, and the disulfide-supported region surrounding the Cys40–Cys126 structural segment. Region-specific index groups were generated in GROMACS, and RMSD values were calculated relative to the globally fitted trajectories. The onset of destabilization in each region was subsequently estimated from smoothed regional RMSD traces. Comparative plots and summary graphics were generated using NumPy [69] and Matplotlib [70].

## Acknowledgements

The Australian Research Council, Linkage Grant LP0883655, supported this work. We gratefully acknowledge Professor Rick Cavicchioli for his support during the initial stages of this project, including funding, scientific guidance, and provision of laboratory facilities and materials. The authors acknowledge the support of and subsidised access to the BMSF, and ICP Laboratories in the UNSW Mark Wainwright Analytical Centre. The authors would like to express their sincere thanks to the International Center of Excellence in Seafood Science and Innovation (ICE-SSI), PSU-GSS 2568-076 from the Faculty of Agro-Industry, Prince of Songkla University, Hat Yai, Songkhla, Thailand for providing facilities for MDS analysis. The authors used CHATGPT5/OPENAI for editing English, word management, and formatting references. The authors reviewed and edited the ChatGPT-generated output and take full responsibility for the content of the publication. Open access publishing facilitated by University of New South Wales, as part of the Wiley-University of New South Wales agreement via the Council of Australasian University Librarians. School of Science, Western Sydney University, Circular Dichroism facility. We thank Professor Paul Wormell for his valuable assistance in editing and critically reviewing the manuscript.

## Author contributions

KSS and HE conceived the original idea. KSS, HE, AP, and JS planned experiments. KSS HE, JS, DA, and AP performed experiments. JS, DA and SB performed MDS analysis. KSS, HE, AP, JS, SB and JRA-W analyzed and discussed the data and wrote or edited the paper. SB, AP and JRA-W contributed materials. All authors approved the final version of the manuscript.

## Data availability statement

The data that support the findings of this study are available in (Figs 1–12, Table 1–8) of this article and Supplementary material containing raw MS data.

## List of abbreviations

VP: versatile-peroxidase
VP-BA: VP from *Bjerkendera adusta*
LiP: lignin-peroxidase
MnP: manganese-peroxidase
CD: circular dichroism
TCEP: Tris (2-carboxyethyl) phosphine

## References

1. Martínez AT, Speranza M, Ruiz-Dueñas FJ, Ferreira P, Camarero S, Guillén F, Martínez MJ, Gutiérrez A, del Río JC. Biodegradation of lignocellulosics: microbial, chemical, and enzymatic aspects of the fungal attack of lignin. Int Microbiol. 2005;8(3):195–204.

2. Pogni R, Baratto MC, Giansanti S, Teutloff C, Verdin J, Valderrama B, Lendzian F, Lubitz W, Vazquez-Duhalt R, Basosi R. Tryptophan-based radical in the catalytic mechanism of versatile peroxidase from Bjerkandera adusta. Biochemistry. 2005;44(11):4267–74. doi:10.1021/bi047474l.

3. Wong DWS. Structure and action mechanism of ligninolytic enzymes. Appl Biochem Biotechnol. 2009;157(2):174–209. doi:10.1007/s12010-008-8279-z.

4. Ruiz-Dueñas FJ, Morales M, García E, Miki Y, Martínez MJ, Martínez AT. Substrate oxidation sites in versatile peroxidase and other basidiomycete peroxidases. J Exp Bot. 2009;60(2):441–52. doi:10.1093/jxb/ern261.

5. Ertan H, Siddiqui KS, Muenchhoff J, Charlton T, Cavicchioli R. Kinetic and thermodynamic characterization of the functional properties of a hybrid versatile peroxidase using isothermal titration calorimetry: insight into manganese peroxidase activation and lignin peroxidase inhibition. Biochimie. 2012;94:1221–1231. doi:10.1016/j.biochi.2012.02.012.

6. Rüttimann-Johnson C, Lamar RT. Polymerization of pentachlorophenol and ferulic acid by fungal extracellular lignin-degrading enzymes. Appl Environ Microbiol. 1996;62(10):3890–3. doi:10.1128/aem.62.10.3890-3893.1996.

7. Raghukumar C, D’Souza-Ticlo D, Verma AK. Treatment of colored effluents with lignin-degrading enzymes: an emerging role of marine-derived fungi. Crit Rev Microbiol. 2008;34(3-4):189–206. doi:10.1080/10408410802526044.

8. Ruiz-Dueñas FJ, Martínez AT. Microbial degradation of lignin: how a bulky recalcitrant polymer is efficiently recycled in nature and how we can take advantage of this. Microb Biotechnol. 2009;2(2):164–77. doi:10.1111/j.1751-7915.2008.00078.x.

9. Torres E, Ayala M, editors. Biocatalysis based on heme peroxidases: peroxidases as potential industrial biocatalysts. Berlin: Springer; 2010.

10. Siddiqui KS, Ertan H, Charlton T, Poljak A, Dawood Khaled AK, Yang X, et al. Versatile peroxidase degradation of humic substances: use of isothermal titration calorimetry to assess kinetics, and applications to industrial wastes. J Biotechnol. 2014;178:1–11.

11. Guerriero G, Hausman J-F, Strauss J, Ertan H, Siddiqui KS. Lignocellulosic biomass: biosynthesis, degradation and industrial utilization. Eng. Life Sci. 2016; 16:1–16. 10.1002/elsc.201400196.

12. Zámocký M, Furtmüller PG, Obinger C. Evolution of structure and function of Class I peroxidases. Arch Biochem Biophys. 2010;500(1):45–57. doi:10.1016/j.abb.2010.03.024.

13. Verdín J, Pogni R, Baeza A, Baratto MC, Basosi R, Vázquez-Duhalt R. Mechanism of versatile peroxidase inactivation by Ca2+ depletion. Biophys Chem. 2006;121(3):163–70. doi:10.1016/j.bpc.2006.01.007.

14. Nie G, Aust SD. Spectral changes of lignin peroxidase during reversible inactivation. Biochemistry. 1997;36(17):5113–5119. doi:10.1021/bi962583o.

15. Sutherland GR, Aust SD. Thermodynamics of binding of the distal calcium to manganese peroxidase. Biochemistry. 1997;36(28):8567–8573. doi:10.1021/bi970484k.

16. George SJ, Kvaratskhelia M, Dilworth MJ, Thorneley RN. Reversible alkaline inactivation of lignin peroxidase involves the release of both the distal and proximal site calcium ions and bishistidine co-ordination of the haem. Biochem J. 1999;344(1):237–244.

17. Reading NS, Aust SD. Role of disulfide bonds in the stability of recombinant manganese peroxidase. Biochemistry. 2001;40(27):8161–8168. doi:10.1021/bi010440i.

18. Tsaprailis G, Chan DWS, English AM. Conformational states in denaturants of cytochrome c and horseradish peroxidases examined by fluorescence and circular dichroism. Biochemistry. 1998;37(7):2004–2016. doi:10.1021/bi971032a.

19. Chattopadhyay K, Mazumdar S. Structural and conformational stability of horseradish peroxidase: effect of temperature and pH. Biochemistry. 2000;39(1):263–270. doi:10.1021/bi990729o.

20. Pina DG, Shnyrova AV, Gavilanes F, Rodríguez A, Leal F, Roig MG, et al. Thermally induced conformational changes in horseradish peroxidase. Eur J Biochem. 2001;268(1):120–126. doi:10.1046/j.1432-1033.2001.01855.x.

21. Carvalho AS, Melo EP, Ferreira BS, Neves-Petersen MT, Petersen SB, Aires-Barros MR. Heme and pH-dependent stability of an anionic horseradish peroxidase. Arch Biochem Biophys. 2003;415(2):257–267. doi:10.1016/S0003-9861(03)00275-3.

22. Feng JY, Liu JZ, Ji LN. Thermostability, solvent tolerance, catalytic activity and conformation of cofactor-modified horseradish peroxidase. Biochimie. 2008;90:1337–1346. doi:10.1016/j.biochi.2008.03.010.

23. Timofeevski SL, Aust SD. Kinetics of calcium release from manganese peroxidase during thermal inactivation. Arch Biochem Biophys. 1997;342(1):169–175. doi:10.1006/abbi.1997.0104.

24. Sutherland GR, Zapanta LS, Tien M, Aust SD. Role of calcium in maintaining the heme environment of manganese peroxidase. Biochemistry. 1997;36(12):3654–3662. doi:10.1021/bi962195m.

25. Sutherland GR, Aust SD. The effects of calcium on the thermal stability and activity of manganese peroxidase. Arch Biochem Biophys. 1996;332(1):128–134. doi:10.1006/abbi.1996.0324.

26. Reading NS, Aust SD. Engineering a disulfide bond in recombinant manganese peroxidase results in increased thermostability. Biotechnol Prog. 2000;16(3):326–333. doi:10.1021/bp0000151.

27. Banci L, Bartalesi I, Ciofi-Baffoni S, Tien M. Unfolding and pH studies on manganese peroxidase: role of heme and calcium on secondary structure stability. Biopolymers. 2003;72(1):38–47. doi:10.1002/bip.10283.

28. Pérez-Boada M, Ruiz-Dueñas FJ, Pogni R, Basosi R, Choinowski T, Martínez MJ, et al. Versatile peroxidase oxidation of high redox potential aromatic compounds: site-directed mutagenesis, spectroscopic and crystallographic investigation of three long-range electron transfer pathways. J Mol Biol. 2005;354(2):385–402. doi:10.1016/j.jmb.2005.09.047.

29. Tsukihara T, Honda Y, Sakai R, Watanabe T, Watanabe T. Mechanism for oxidation of high-molecular-weight substrates by a fungal versatile peroxidase, MnP2. Appl Environ Microbiol. 2008;74:2873–2881. doi:10.1128/AEM.02080-07.

30. Morales M, Mate MJ, Romero A, Martínez MJ, Martínez ÁT, Ruiz-Dueñas FJ. Two oxidation sites for low redox potential substrates: a directed mutagenesis, kinetic, and crystallographic study on Pleurotus eryngii versatile peroxidase. J Biol Chem. 2012;287(49):41053–41067. doi:10.1074/jbc.M112.405548.

31. Garcia-Ruiz E, Gonzalez-Perez D, Ruiz-Dueñas FJ, Martínez AT, Alcalde M. Directed evolution of a temperature-, peroxide- and alkaline pH-tolerant versatile peroxidase. Biochem J. 2012;441(1):487–498. doi:10.1042/BJ20111199.

32. Ren Y, Ang D, Ertan H, Poljak A, Aldrich-Wright JR, Bridge WJ, Siddiqui KS. Molecular dynamics simulations and fluorescence spectroscopy suggest reduced tryptophan-to-heme energy transfer facilitates lignin degradation in ClassII peroxidases. FEBS J. 2026;293:6467–6480. doi: org/10.1111/febs.70584

33. Clarke J, Fersht AR. Engineered disulfide bonds as probes of the folding pathway of barnase: increasing the stability of proteins against the rate of denaturation. Biochemistry. 1993;32(16):4322–4329. doi:10.1021/bi00067a022.

34. Siddiqui KS, Poljak A, De Francisci D, et al. A chemically modified alpha-amylase with a molten-globule state has entropically driven enhanced thermal stability. Protein Eng Des Sel. 2010;23(10):769–780. doi:10.1093/protein/gzq051.

35. Ertan H, Cassel C, Verma A, Poljak A, Charlton T, Aldrich-Wright J, Omar SM, Siddiqui KS, Cavicchioli R. A new broad specificity alkaline metalloprotease from a Pseudomonas sp. isolated from refrigerated milk: Role of calcium in improving enzyme productivity. Journal of Molecular Catalysis B: Enzymatic. 2015 Mar 1;113:1–8.

36. Sykes PA, Shiue H, Walker JR, Bateman RC. Determination of myoglobin stability by visible spectroscopy. J Chem Educ. 1999;76:1283–1284.

37. Brill AS, Williams RJP. The absorption spectra, magnetic moments and the binding of iron in some haemoproteins. Biochem J. 1961;78(2):246–253. doi:10.1042/bj0780246.

38. Smulevich G. Understanding heme cavity structure of peroxidases: comparison of electronic absorption and resonance Raman spectra with crystallographic results. Biospectroscopy. 1998;4(5 Suppl):S3–S17.

39. Sugita Y, Nagai M, Yoneyama Y. Circular dichroism of hemoglobin in relation to the structure surrounding the heme. J Biol Chem. 1971;246:383–388.

40. Nagai M, Nagai Y, Aki Y, Sakurai H, Mizusawa N, Ogura T, et al. Heme orientation of cavity mutant hemoglobins (His F8→Gly) in either α or β subunits: circular dichroism, (1)H NMR, and resonance Raman studies. Chirality. 2016;28:585–592. doi:10.1002/chir.22620.

41. Yonetani T, Wilson DF, Seamonds B. Studies on cytochrome c peroxidase. 8. The effect of temperature on light absorptions of the enzyme and its derivatives. J Biol Chem. 1966;241(22):5347–52.

42. Smulevich G, Paoli M, De Sanctis G, Mantini AR, Ascoli F, Coletta M. Spectroscopic evidence for a conformational transition in horseradish peroxidase at very low pH. Biochemistry. 1997;36(3):640–9. doi:10.1021/bi960427b.

43. Sáez-Jiménez V, Fernández-Fueyo E, Medrano FJ, Romero A, Martínez AT, Ruiz-Dueñas FJ. Improving the pH-stability of versatile peroxidase by comparative structural analysis with a naturally-stable manganese peroxidase. PLoS One. 2015;10(10):e0140984. doi:10.1371/journal.pone.0140984.

44. Jia Y, Cocker C, Sampath J. Insights into protein unfolding under pH, temperature, and shear using molecular dynamics simulations. Biomacromolecules. 2025;26(4):2095–2105. doi:10.1021/acs.biomac.4c00991.

45. Sundaramoorthy M, Kishi K, Gold MH, Poulos TL. The crystal structure of manganese peroxidase from Phanerochaete chrysosporium at 2.06 Å resolution. J Biol Chem. 1994;269(52):32759–32767.

46. Ruiz-Dueñas FJ, Morales M, Pérez-Boada M, Choinowski T, Martínez MJ, Piontek K, et al. Manganese oxidation site in Pleurotus eryngii versatile peroxidase: a site-directed mutagenesis, kinetic, and crystallographic study. Biochemistry. 2007;46(1):66–77. doi:10.1021/bi061542h.

47. Poulos TL. Thirty years of heme peroxidase structural biology. Arch Biochem Biophys. 2010;500(1):3–12. doi:10.1016/j.abb.2010.02.008.

48. Sundaramoorthy M, Kishi K, Gold MH, Poulos TL. Crystal structures of substrate binding site mutants of manganese peroxidase. J Biol Chem. 1997;272(28):17574–17580. doi:10.1074/jbc.272.28.17574.

49. Gao Y, Zheng L, Li JJ, Du Y. Insight into the impact of two structural calcium ions on the properties of Pleurotus eryngii versatile ligninolytic peroxidase. Arch Biochem Biophys. 2016 Dec 15;612:9–16. doi: 10.1016/j.abb.2016.10.004.

50. Gao Y, Li JJ, Zheng L, Du Y. Rational design of Pleurotus eryngii versatile ligninolytic peroxidase for enhanced pH and thermal stability through structure-based protein engineering. Protein Eng Des Sel. 2017 Nov 1;30(11):743–751. doi: 10.1093/protein/gzx055.

51. Poulos TL. Heme enzyme structure and function. Chem Rev. 2014;114(7):3919–3962. doi:10.1021/cr400415k.

52. Sievers F, Wilm A, Dineen DG, Gibson TJ, Karplus K, Li W, et al. Fast, scalable generation of high-quality protein multiple sequence alignments using Clustal Omega. Mol Syst Biol. 2011;7:539. doi:10.1038/msb.2011.75.

53. Abramson J, Adler J, Dunger J, Evans R, Green T, Pritzel A, Ronneberger O, Willmore L, Ballard AJ, Bambrick J, Bodenstein SW, Evans DA, Hung CC, O’Neill M, Reiman D, Tunyasuvunakool K, Wu Z, Žemgulytė A, Arvaniti E, Beattie C, Bertolli O, Bridgland A, Cherepanov A, Congreve M, Cowen-Rivers AI, Cowie A, Figurnov M, Fuchs FB, Gladman H, Jain R, Khan YA, Low CMR, Perlin K, Potapenko A, Savy P, Singh S, Stecula A, Thillaisundaram A, Tong C, Yakneen S, Zhong ED, Zielinski M, Žídek A, Bapst V, Kohli P, Jaderberg M, Hassabis D, Jumper JM. Accurate structure prediction of biomolecular interactions with AlphaFold 3. Nature. 2024;630(8016):493–500. doi:10.1038/s41586-024-07487-w.

54. Meng EC, Goddard TD, Pettersen EF, Couch GS, Pearson ZJ, Morris JH, Ferrin TE. UCSF ChimeraX: tools for structure building and analysis. Protein Sci. 2023;32:e4792. doi:10.1002/pro.4792.

55. Lakowicz JR. Principles of fluorescence spectroscopy. 3rd ed. New York: Springer; 2006.

56. Cavicchioli R, Curmi PMG, Siddiqui KS, Thomas T. Proteins from psychrophiles. In: Rainey FA, Oren A, editors. Extremophiles: methods in microbiology. Vol. 35. Academic Press; 2006. p. 395–436.

57. Kelly SM, Jess TJ, Price NC. How to study proteins by circular dichroism. Biochim Biophys Acta. 2005;1751(2):119–139. doi:10.1016/j.bbapap.2005.06.005.

58. Nagai M, Nagai Y, Aki Y, Imai K, Wada Y, Nagatomo S, Yamamoto Y. Effect of reversed heme orientation on circular dichroism and cooperative oxygen binding of human adult hemoglobin. Biochemistry. 2008;47:517–525.

59. Coetzee PP, Steffens FE, Eiselen RJ, Augustyn OP, Balcaen L, Vanhaecke F. Multi-element analysis of South African wines by ICP-MS and their classification according to geographical origin. J Agric Food Chem. 2005;53(13):5060–5066. doi:10.1021/jf048268n.

60. Van der Spoel D, Lindahl E, Hess B, Groenhof G, Mark AE, Berendsen HJC. GROMACS: fast, flexible, and free. J Comput Chem. 2005;26(16):1701–1718. doi:10.1002/jcc.20291.

61. Huang J, Rauscher S, Nawrocki G, Ran T, Feig M, de Groot BL, et al. CHARMM36m: an improved force field for folded and intrinsically disordered proteins. Nat Methods. 2017;14(1):71–73. doi:10.1038/nmeth.4067.

62. Harrach MF, Drossel B. Structure and dynamics of TIP3P, TIP4P, and TIP5P water near smooth and atomistic walls of different hydroaffinity. J Chem Phys. 2014;140(17):174501. doi:10.1063/1.4872239.

63. Marcisz M, Samsonov SA. Solvent model benchmark for molecular dynamics of glycosaminoglycans. J Chem Inf Model. 2023;63(7):2147–2157. doi:10.1021/acs.jcim.2c01472.

64. Hess B, Bekker H, Berendsen HJC, Fraaije JGEM. LINCS: a linear constraint solver for molecular simulations. J Comput Chem. 1997;18(12):1463–1472. doi:10.1002/(SICI)1096-987X(199709)18:123.0.CO;2-H.

65. Simmonett AC, Brooks BR. A compression strategy for particle mesh Ewald theory. J Chem Phys. 2021;154(5):054112. doi:10.1063/5.0040966.

66. Adcock SA, McCammon JA. Molecular dynamics: survey of methods for simulating the activity of proteins. Chem Rev. 2006;106(5):1589–1615. doi:10.1021/cr040426m.

67. Bussi G, Donadio D, Parrinello M. Canonical sampling through velocity rescaling. J Chem Phys. 2007;126(1):014101. doi:10.1063/1.2408420.

68. Parrinello M, Rahman A. Polymorphic transitions in single crystals: a new molecular dynamics method. J Appl Phys. 1981;52(12):7182–7190. doi:10.1063/1.328693.

69. Harris CR, Millman KJ, van der Walt SJ, Gommers R, Virtanen P, Cournapeau D, et al. Array programming with NumPy. Nature. 2020;585(7825):357–362. doi:10.1038/s41586-020-2649-2.

70. Hunter JD. Matplotlib: a 2D graphics environment. Comput Sci Eng. 2007;9(3):90–95. doi:10.1109/MCSE.2007.55.

71. Vitello LB, Erman JE, Miller MA, Mauro JM, Kraut J. Effect of Asp-235→Asn substitution on the absorption spectrum and hydrogen peroxide reactivity of cytochrome c peroxidase. Biochemistry. 1992;31(46):11524–35. doi:10.1021/bi00161a034.

72. Smulevich G, Neri F, Marzocchi MP, Welinder KG. Versatility of heme coordination demonstrated in a fungal peroxidase. Absorption and resonance Raman studies of Coprinus cinereus peroxidase and the Asp245→Asn mutant at various pH values. Biochemistry. 1996;35(32):10576–85. doi:10.1021/bi9605898.

73. Yonetani T, Anni H. Yeast cytochrome c peroxidase. Coordination and spin states of heme prosthetic group. J Biol Chem. 1987;262(20):9547–54.

