## Supplementary Table for "The Structural Basis of Thermal Unfolding in Class II Versatile Peroxidase Reveals a Labile Heme-Adjacent Region Underlying Early Enzyme Inactivation"


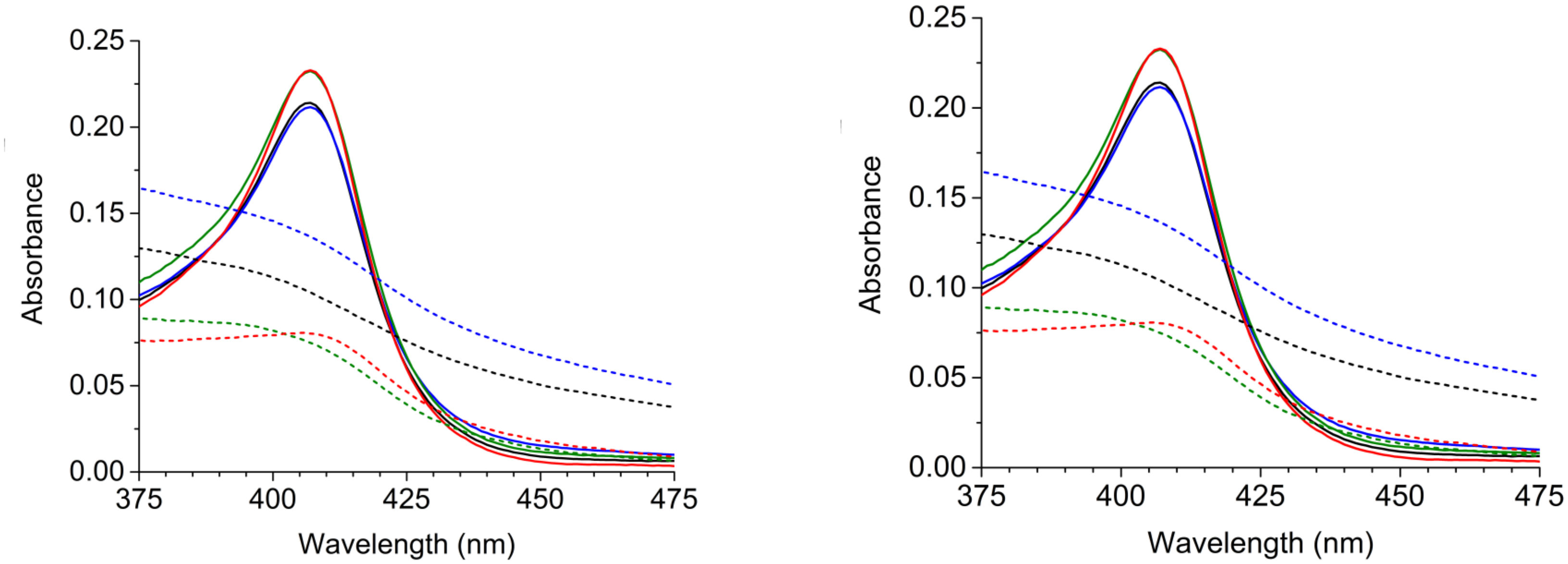



**Supplementary Figure 1.** Spectra in the absorbance range in the absence (left) and presence (right) of TCEP. Solid line, at room temperature; dotted line, after heating at 70 °C followed by cooling.

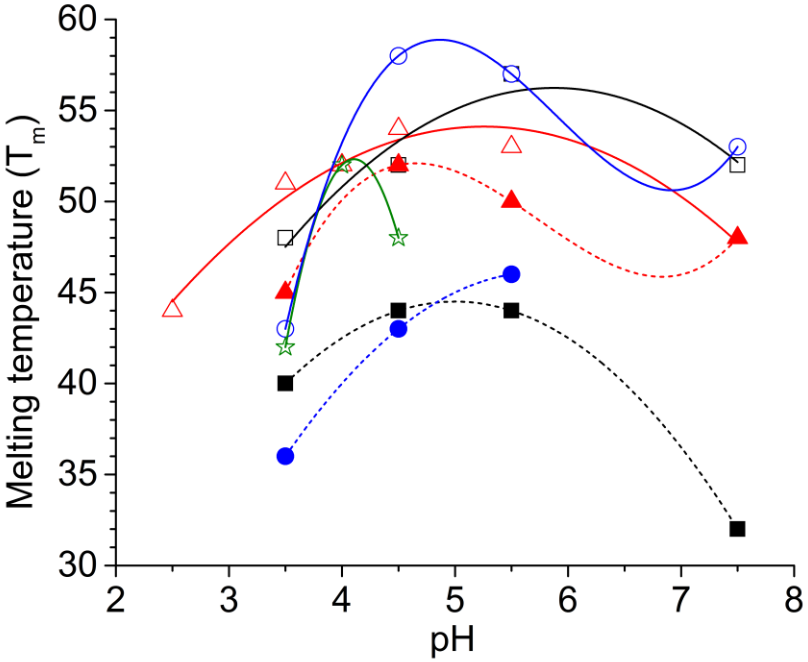


**Supplementary Figure 2**. Melting temperature ($T_m$) vs pH of VP using various techniques. Open symbols, without TCEP; filled symbols, + TCEP. Green star, enzyme inactivation; blue circle, far-UV CD; black square, Soret band; red triangle, fluorescence.

**Supplementary Table 1.** MS data of VP pre-treated with TCEP.

| VP peptides [a] | | theoretical monoisotopic mass<br>(non-protonated precursor mass) | | | observed monoisotopic mass [d]<br>(charge state, mascot ion score [e]) | |
|---|---|---|---|---|---|---|
| | **VP sequence position** | **Non modified** | **CAC [b]** | **CMC [c]** | **control** | **TCEP treated** |
| R.VA**C**PDGVNTATNAA**C**.C | 28 - 42 | | 1xCAC30 & 1xCMC42 = 1520.6236 | | 761.3182 ($2^+$, 35) | |
| R.VA**C**PDGVNTATNAA**CC**.A | 28 - 43 | | 1xCAC 30 & 2xCMC 42-43 = 1681.6382 | | 841.8267 ($2^+$, 87) | |
| D.GVNTATNAA**CC**ALFAVR.D (2x CMC) | 33 - 49 | | | 2xCMC 42-43 = 1796.8185 | | 899.4167 ($2^+$, 89) |
| V.NTATNAA**CC**ALFAVR.D | 35 - 49 | | | 2xCMC 42-43 = 1640.7287 | 547.9172 ($3^+$, 46) | 821.3702 ($2^+$, 86) |
| N.TATNAA**CC**ALFAVR.D | 36-49 | | 1xCAC 42, 1xCMC 43 = 1525.7017 | | | 763.8577 ($2^+$, 82) |
| N.TATNAA**CC**ALFAVR.D | 36-49 | | | 2xCMC 42-43 = 1526.6857 | | 764.3481 ($2^+$, 65) |
| T.NAA**CC**ALFAVR.D | 39 - 49 | | | 2xCMC 42-43 = 1253.5533 | | 627.7822 ($2^+$, 50) |
| R.DDIQQNLFDGGE.C | 50 - 61 | 1349.5735 | | | 675.7942 ($2^+$, 68) | 675.7936 ($2^+$, 86) |
| R.DDIQQNLFDGGE**C**.G | 50 - 62 | | 1xCAC 62 = 1509.6042 | | 755.8087 ($2^+$, 56) | |
| R.DDIQQNLFDGGE**C**GEEVHESLR.L | 50 - 71 | | 1xCAC 62 = 2546.0980 | | | 849.7055 ($3^+$, 62) |
| N.LFDGGE**C**GEEVHESLR.L | 56 - 71 | | | 1xCMC 62 = 1833.7839 | 917.8976 ($2^+$, 68) | |
| N.LFDGGE**C**GEEVHESLR.L | 56 - 71 | | 1xCAC 62 = 1832.7999 | | 611.9402 ($3^+$, 39) | |

| | | | | | | |
|---|---|---|---|---|---|---|
| N.LFDGGE**C**GEEVHES.L | 56 - 69 | | | 1xCMC 62 = 1564.5988 | 783.3066 ($2^+$, 47) | |
| L.FDGGE**C**GEEVHESLR.L | 57 - 71 | | 1xCAC 62 = 1719.7159 | | 860.8647 ($2^+$, 68) | |
| H.DAIGISPSLAATGK.F | 66 - 89 | 1299.7034 | | | 650.8582 ($2^+$, 57) | |
| D.AIGISPSLAATGK.F | 67 - 89 | 1184.6765 | | | 593.3456 ($2^+$, 51) | 593.3456 ($2^+$, 45) |
| R.LTFHDAIGISPSLAATGK.F | 62 - 89 | 1797.9625 | | | 899.9877 ($2^+$, 88) | 600.3275 ($3^+$, 37) |
| T.FHDAIGISPSLAATGK.F | 64 - 89 | 1583.8308 | | | 792.9217 ($2^+$, 69) | |
| N.GVDEIINAQKPFVAK.H | 114 - 128 | 1627.8933 | | | | 814.9537 ($2^+$, 61) |
| P.FDSVTDILNR.F | 176 - 185 | 1178.5932 | | | 590.3027 ($2^+$, 81) | |
| F.DSVTDILNR.F | 177 - 185 | 1031.5247 | | | 516.7692 ($2^+$, 58) | |
| R.FADAGGFFTTQE.V | 186 - 196 | 1142.4880 | | | 572.2516 ($2^+$, 60) | |
| S.GNQGEVESPLAGEIR.L | 248 - 262 | 1554.7638 | | | 778.3892 ($2^+$, 86) | |
| G.TSGNQGEVESPLAGEIR.L | 246 - 262 | 1742.8435 | | | 872.4307 ($2^+$, 78) | |
| N.QGEVESPLAGEIR.L | 250 - 262 | 1383.6994 | | | 692.8567 ($2^+$, 73) | 692.8582 ($2^+$, 64) |
| R.LQSDADFAR.D | 263 - 271 | 1021.4829 | | | 511.7481 ($2^+$, 52 ) | 511.7481 ($2^+$, 44) |
| R.LQSDADFARD.S | 263 - 272 | 1136.5098 | | | | 569.2617 ($2^+$, 56) |
| R.TA**C**EWQSFVNNQPR.M | 275 - 288 | | | 1xCMC 277 = 1736.7577 | 579.9258 ($3^+$, 44) | |
| R.TA**C**EWQSFVNNQPR.M | 275 - 288 | | 1xCAC 277 = 1735.7737 | | | 579.5975 (3+, 45) |
| R.TA**C**EWQSFVNNQPR.M | 275 - 288 | | Acrylamide modified C 277 = 1749.7893 | | 875.9001 (2+, 63) | |
| W.QSFVNNQPR.M | 280 - 288 | 1088.5363 | | | 545.2747 ($2^+$, 36) | 545.2751 ($2^+$, 39) |

| | | | | | | |
|---|---|---|---|---|---|---|
| R.MQVLFK.A (dioxidation on M) | 289 - 294 | 796.4153 | | | 399.2151 ($2^+$, 44) | 399.2146 ($2^+$, 44) |
| R.MQVLFK.A (oxidation on M) | 289 - 294 | 780.4204 | | | 391.2171 ($2^+$, 35) | 391.2171 ($2^+$, 36) |
| R.GSHLPAGNTLDDIEQA**C**.A | 327 - 343 | | 1xCAC 343 = 1796.7999 | | 899.4037 ($2^+$, 71) | |

Blank boxes in the “observed monoisotopic mass” columns indicate that no mass spectrometry data was obtained.

[a] Cysteine containing peptides are highlighted in red and the cysteines underscored. VP contains eight cysteine residues, which are bound within four disulphide bonds in the fully active enzyme, as follows: C30-C43, C42-C313, C62-C148, C277-C343 (sequence positions based on RBPa precursor [Bjerkandera sp. B33/3], accession number gi|28864168). Our LTQ-FT data has provided information on at least one cysteine from each of the four disulfide pairs (*i.e*., C30, C42, C43, C62, C277 and C343), allowing us to determine the state of each of the disulfide bonds following TCEP treatment. The total sequence coverage of the LTQ-FT data on the mature VP sequence is *ca* 47%.

[b] CAC represents carbamidomethylcysteine. Presence of this modification would imply reduction of disulphide bond/s during the initial TCEP (20mM) pre-treatment. Both CAC and CMC modifications were observed following TCEP treatment.

[c] CMC represents carboxymethylcysteine. Presence of this modification implies that disulphides were intact following the initial TCEP pre-treatment and iodoacetamide alkylation, and were only reduced and alkylated following the harsher DTT treatment (50mM, $37^{o}C$, pH 7, 30min) followed by iodoacetic acid alkylation. Several of the cysteines detected had the CMC modification still present, indicating a level of resistance even to the 20mM TCEP.

[d] parent ion masses acquired on the LTQ-FT have a mass error of ≤ 5ppm. [e] Mascot ion scores are reported for LTQ-FT ESI MSMS spectra where at least 3 consecutive b or y sequence ions were observed (most typically 5-8 ions) with at least a 3:1 signal:noise ratio (more typically the signal:noise ratio was > 50:1).

**Supplementary Table 2.** VP disulfides according to the relative strength of each disulfide, inferred from mass spectrometry evidence of free or disulfide-linked forms of each cysteine.

| VP disulphides | Relative strength of the disulfide | Evidence of whether cysteines are in free or disulfide-linked form following DTT or TCEP pre-treatment. |
| --- | --- | --- |
| **C30 – C43** (*C8-C21 in the mature sequence*) | Least labile (strongest) | Under TCEP treatment, only the disulfide-linked version of C21 was found. |
| **C42 – C313** (*C20-C291 in the mature sequence*) | Partially labile | Under TCEP treatment, a mixture of “free cys” and disulfide-linked versions of C20 were found. |
| **C62 – C148 (***C40-C126 in the mature sequence*) | Moderately labile | Under TCEP treatment only the “free Cys” version of C40 was found. |
| **C277 – C343 (***C255-C321 in the mature sequence* | Most labile (weakest) | Under TCEP pre-treatment, only the free version of C255 was found. |
| Inferred order of Cys relative disulfide strength | **Strongest S-S** C30-C43 > C42-C313 > C62-C148 > C277-C343 **Weakest S-S** | |

**Supplementary Table 3.** Analysis of far-UV CD spectra for secondary structures using CDNN Software.

| **Secondary structures**<br>**Conditions** | **Helix (%)** | **β-sheet (%)** | **β-turn (%)** | **Random coil (%)** |
| --- | --- | --- | --- | --- |
| **pH 3.5:** | $\Delta_{F-D}$ | $\Delta_{F-D}$ | $\Delta_{F-D}$ | $\Delta_{F-D}$ |
| **No TCEP** | 35 | -12 | -5 | -19 |
| **20 mM TCEP** | 26 | -5 | -5 | -19 |
| **pH 4.5:** | | | | |
| **No TCEP** | 29 | -11 | -4 | -17 |
| **20 mM TCEP** | 29 | -13 | -5 | -20 |
| **pH 5.5:** | | | | |
| **No TCEP** | 25 | -7 | -4 | -12 |
| **20 mM TCEP** | 17 | -10 | -3 | -13 |
| **pH 7.5:** | | | | |
| **No TCEP** | 13 | - 3 | -2 | -6 |

$\Delta_{F-D}$, folded (F) - denatured (D)
